# CRISPR Screen Identifies TOP3B as a Key Regulator in RNA Splicing

**DOI:** 10.64898/2026.12.06.771151

**Authors:** Sourav Saha, Anjali Dhall, Amit K. Behera, Keli Agama, Tapan K. Maity, Lisa M. Jenkins, Michael Aregger, Thomas Gonatopoulos-Pournatzis, Yves Pommier, Shar-yin N. Huang

## Abstract

Among the six human topoisomerases, topoisomerase IIIβ (TOP3B) is uniquely capable of catalyzing topological conversions of RNA in addition to DNA. Although TOP3B orthologs exist in all domains of life, their cellular functions remain undefined. To characterize the molecular functions of TOP3B, we performed a genome-wide CRISPR-Cas9 loss-of-function screen in human wild-type and *TOP3B* knockout cells. Genetic interaction analysis identified extensive functional connections between TOP3B and RNA-processing pathways, with the spliceosome emerging as a prominent vulnerability in HAP1 *TOP3B* knockout cells. Consistent with these findings, affinity purification coupled with mass spectrometry showed TOP3B physically associates with spliceosome components. Transcriptomic analyses of multiple human *TOP3B*-deficient cancer cell lines revealed widespread changes in alternative splicing patterns, suggesting that loss of TOP3B leads to dysregulation of pre-mRNA splicing, with the most pronounced effects in long transcripts or long exons/introns. Our study establishes TOP3B as an important regulator in pre-mRNA splicing.

## Introduction

The unwinding and restoration of the DNA double helix generate torsional tensions that need to be removed by topoisomerases to allow DNA to be transcribed, replicated, repaired and packaged into chromatin without compromising genome integrity and stability ^1^. All topoisomerases transiently cleave the DNA backbone with a tyrosine residue, allowing the DNA strands to pass/swivel around each other to relieve torsional strain prior to religation. Although all six human topoisomerases can act on DNA, only topoisomerase IIIβ (TOP3B), a member of the Type IA topoisomerase family, can also act on RNA ^2–5^. RNA topoisomerase likely fulfills a fundamental function, given that RNA topoisomerase activity has been found in all three domains of life ^5^.

TOP3B forms a heterotrimeric complex with Tudor Domain Containing Protein 3 (TDRD3) and Fragile X Mental Retardation Protein (FMRP), where the conserved RGG domain of TOP3B is critical for its ability to bind RNA ^2,3^. TOP3B deficiency in humans is associated with neurodevelopmental disorders, including schizophrenia, cognitive impairment and autism ^2–4,6^. Flies deficient in TOP3B show aberrant development of neuromuscular junctions ^3,4^. Mouse models deficient in TOP3B or TDRD3 also show aneuploidy, autoimmunity, cognitive impairment, altered brain neuro-connectivity, infertility and reduced lifespan ^7–11^, suggesting that TOP3B is important for neuronal development or maintenance.

Lack of TOP3B also leads to genome instability and cancers ^12–14^, potentially via R-loop accumulation ^12,15–19^ and translation dysregulation ^2,3,20,21^. Mapping of TOP3B binding sites on RNA using eCLIP-seq revealed that TOP3B primarily interacts with the coding region of a subset of mRNAs, including many genes identified as risk genes for autism and schizophrenia ^21–24^. These observations underscore the breadth of TOP3B cellular functions, since TOP3B controls both DNA or RNA topology, localizes both in the nucleus and cytosol, and can form complexes with different factors to perform distinct functions ^17^.

To probe the cellular functions of TOP3B in an unbiased manner, we carried out a genome-wide CRISPR-Cas9 loss-of-function (LOF) screen in wild-type and *TOP3B* knockout human HAP1 cells, which confirmed previously reported TOP3B association with the translation pathway ^21^. Yet, the strongest functional interactions of TOP3B in the screen was with the spliceosome, which was corroborated by co-immunoprecipitation mass spectrometry (co-IP-MS) experiments across five different human cancer cell lines. We also found that *TOP3B* mRNA expression is positively correlated with the expression of many components of the spliceosome in cancer cell lines and tumor tissues. Finally, RNA-sequencing analyses showed that lack of TOP3B leads to changes in alternative splicing (AS) patterns, especially in long transcripts or long introns/exons. Together, our data uncovered an important role of TOP3B in the programmed splicing of pre-mRNA transcripts.

## Materials and methods

### Mammalian cell culture and cell line engineering

HAP1-Cas9 and HT1080-Cas9 cells stably expressing high levels of Cas9 were generated with lenti-SpCas9 hygro (Addgene #104995) and were gifted by Dr. Yuichi Machida of NCI. Generation of HAP1-Cas9-*TOP3BKO* and HT1080-Cas9-*TOP3BKO* were carried out as described previously and confirmed with immunoblotting (Fig. S1A) ^16,25^. All cell lines (HAP1, HT1080, HCT116, K562, and HEK293 cells) were cultured using conditions recommended by ATCC in either IMEM or DMEM (Life Technologies), supplemented with 10% (v/v) FBS (Gemini), 100 U/mL penicillin, 100 μg/mL streptomycin, and 1 x GlutaMax (Thermo Fisher Scientific), incubated at 37°C with 5% CO_2_.

### CRISPR screen, NGS library construction and sequencing

The genome-wide loss-of-function CRISPR screen was carried out following previously published protocol ^26^. Briefly, the HAP1-Cas9 and HAP1-Cas9-*TOP3BKO* cells were transduced with pooled lentivirus containing the Brunello Human CRISPR Knockout Library (Addgene #73178-LV) at MOI = 0.3 (empirically determined) and selected with 1 μg/mL puromycin 24 h post transduction. 48 h post puromycin selection, all cells were collected (Day 0) at 400-fold library coverage or passaged in triplicates for additional 19 days (Day 19). Each cell culture sample was maintained at 400-fold library coverage throughout the entire experiment. Genomic DNA (gDNA) was purified from all samples using the Wizard Genomic DNA Purification Kit (Promega #A1120) and quantified with Qubit dsDNA BR Assay (Thermo Fisher Scientific #Q32853). NGS library was constructed first by PCR1 from the extracted gDNA with 100-fold library coverage (Primers: PCR1-F/PCR1-R, sequence listed in Table S14) (NEBNext Ultra II Q5 Master Mix #M0544, NEB). The PCR1 products were purified prior to serving as template for PCR2 (NEB Monarch Spin PCR & DNA Cleanup Kit #T1130, NEB). Subsequent PCR2 generated unique i5 and i7 barcode indices for each sample (Primers: PCR2-D501-6-F/PCR2-D701-7-R, Table S14) (NEBNext Ultra II Q5 Master Mix #M0544, NEB); all samples were gel purified (NEB Monarch Spin DNA Gel Extraction Kit, T1120) and the concentration of PCR2 products were determined by TapeStation (High Sensitivity D1000 ScreenTape, Agilent), prior to NGS sequencing on Illumina using NextSeq 2000 XLEAP-SBS kit.

### CRISPR screen data analysis and STRING network enrichment analysis

The raw fastq files of the CRISPR screen were processed using MAGeCK (Model-based Analysis of Genome-wide CRISPR-Cas9 Knockout) software package ^27,28^ (version 0.5.9.5). The “mageck count” function was used to quantify read counts from single-guide RNAs (sgRNA) using the reference sgRNA library (Table S16). The normalized count matrix was used for downstream analysis. MAGeCK-VISPR version 0.5.6 was used to assess the library performance, quality and experiment robustness. We examined sequencing-depth across samples, library complexity and uniformity using Gini-index. Normalized sgRNA counts were used to perform principal component analysis (PCA) and pairwise correlation analysis to check the reproducibility within replicates. We evaluated the dropout rate of essential vs. non-essential genes. The screen quality was assessed by Quality Score (QS) Cohen’s *d*, which computes mean logFC between non-essential and essential genes divided by the pooled stranded deviation of the reference gene sets ^29^:

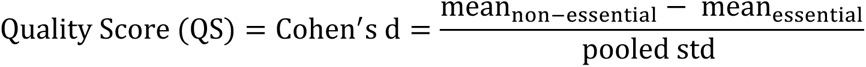

High QS reflects clear separation between essential and non-essential genes, indicating improved signal-to-noise ratio. The “mageck mle” function was used to compute beta scores per gene from sgRNA count matrix. These beta values were further used to perform quality checks and comparing the distributions of known core-essential and non-essential genes. MAGeCKFlute, ggplot2, clusterProfiler R packages was used to generate the QC plots, scatter plots and heatmaps.

STRING network enrichment analysis was carried out using “Multiple proteins” function at string-db.org (Version 12.0), selected for highest confidence (0.9), where disconnected notes in the network were removed for the sake of clarity. Top cellular pathways (lowest FDR) in KEGG Pathways were selected for visual representation, while the disease pathways were omitted for the sake of clarity.

### Two-color competitive growth assays

The two-color competition growth assays were performed according to procedures previously described ^30^. Briefly, guide RNA for *AAVS1*, *SNRPA1* and *POLR2A* (sequence listed in Table S15) were cloned into NLS-mCherry-sgRNA or NLS-GFP-sgRNA (a gift from Daniel Durocher, Addgene #185474 and #185473) at the BsmBI site (In-Fusion Snap Assembly Master Mix, Takara Bio) (NEB Stable Competent E. coli, NEB). Lentivirus particles containing the appropriate transfer plasmid were generated in HEK293T cells using Lenti-X Packaging Single Shots (Takara Bio) following the manufacturer’s instructions. HAP1-Cas9 and HT1080-Cas9 (WT and *TOP3BKO*) cells were transduced with lentivirus containing NLS-mCherry-sg*AAVS1* or NLS-GFP-sgRNA targeting a gene of interest (*SNRPA1* or *POLR2A*) in the presence of 8 μg/mL polybrene. 24 h post transduction, transduced cells were selected with 1 μg/mL puromycin for 48 h, at which point the NLS-mCherry-sg*AAVS1* and NLS-GFP-sgRNA (*SNRPA1* or *POLR2A*) cells were mixed at 1:1 ratio (1000 cells each) and seeded in μ-Slide 8 well chambered coverslips (ibidi #80826). 24 h post initial plating, all cells were imaged (t = 0) on a BioTek BioSpa/Cytation 5 Live Cell Analysis System (Agilent) every 24 h in both the GFP and Texas Red channels. Cells were subcultured when near-confluency was reached during the course of the experiment (up to 10 d), and the ratio of green to red cells was quantified and calculated for every time point using the Gen5 analysis software (Agilent).

### Co-Immunoprecipitation-mass spectrometry

Co-IP-MS was carried out similarly to previously described ^16^. Briefly, 10^7 cells were washed with PBS and incubated on a shaker with IP lysis buffer to a final volume of 900 μL (50 mM Tric-HCl, pH = 7.4, 150 mM NaCl, 1 mM EDTA, 1 % NP-40, 0.2 % Triton X-100, 5 % glycerol, 1 mM DTT, 20 mM N-ethylmaleimide and protease inhibitor cocktail) supplemented with 2 μL benzonase (Sigma-Aldrich #E8263) and incubated on ice for 30 min, followed by sonication (thrice, 40 % power for 30 s pulse and 1 min rest) and clarified by centrifugation for 30 min at 4°C at 15k RCF. A fraction of the clarified supernatant was saved as input control, and the rest was diluted 3 to 4-fold in IP lysis buffer, with addition of anti-TOP3B (Abcam #AB_183520) or IgG antibodies (3 μg/mL) and incubated overnight at 4°C with constant rotation. Next day, 1/30 volume of A/G magnetic beads (Thermo Fisher Scientific #26162) were added to the samples for additional incubation of 4 h. The magnetic beads were then collected and washed with RIPA buffer twice (150 mM NaCl, 1 % NP-40, 0.5 % sodium deoxycholate, 0.1 % SDS, 50 mM Tris, pH = 7.5, 1 mM DTT and protease inhibitor cocktail).

For MS analysis, the proteins with eluted from beads and digested with trypsin overnight using S-traps (Protifi) following the manufacturer’s protocol. Dried peptides were solubilized in 5 % acetonitrile and 0.05 % trifluoroacetic acid solution and applied to a trapping column and separated on a 75 μm × 15 cm, 2 μm Acclaim PepMap reverse phase column (Thermo Fisher Scientific) using an UltiMate 3000 RSLCnano HPLC (Thermo Fisher Scientific). Peptides were separated at a flow rate of 300 nL/min followed by online analysis by tandem mass spectrometry using either a Thermo Orbitrap Fusion Lumos mass spectrometer or a Thermo Orbitrap Exploris 480 mass spectrometer. Peptides were eluted into the mass spectrometer using a linear gradient from 95 % mobile phase A (0.1 % formic acid in water) to 35 % mobile phase B (0.1 % formic acid in acetonitrile) over 120 min 96% mobile phase A (0.1 % formic acid in water) to 30 % mobile phase B (0.1% formic acid in acetonitrile) over 100 min for analysis on the Fusion Lumos or from 4-35 % B over 120 min on the Exploris 480. For analysis on the Fusion Lumos, parent full-scan mass spectra collected in the Orbitrap mass analyzer set to acquire data at 120,000 FWHM resolution and HCD fragment ions detected in Orbitrap at 30,000 resolutio. For analysis on the Exploris 480, parent full-scan mass spectra acquired at 120,000 FWHM resolution and product ion spectra at 15,000 resolution. Proteome Discoverer 3.0 (Thermo Fisher Scientific) was used to search the data against human proteins from the UniProt database using SequestHT. The search was limited to tryptic peptides, with maximally two missed cleavages allowed. Cysteine carbamidomethylation was set as a fixed modification, and methionine oxidation was set as a variable modification. The precursor mass tolerance was 10 ppm, and the fragment mass tolerance was 0.02 Da. The Percolator node was used to score and rank peptide matches using a 1% false discovery rate.

### Immunoblotting and antibodies

Whole cell lysates were prepared by resuspending cells in RIPA buffer (150 mM NaCl, 1 % NP-40, 0.5 % sodium deoxycholate, 0.1 % SDS, 50 mM Tris, pH = 7.5, 1 mM DTT and protease inhibitor cocktail), agitated for 30 min at 4°C, followed by sonication trice for 30 s with 40 % pulse, then clarified by centrifugation for 15 min at 4°C at 15k RCF. Protein concentrations of lysates were determined using DC protein Assay (BioRad) before mixing with tris-glycine SDS sample buffer (Thermo Fisher Scientific). Equal amounts of lysates were resolved on Novex tris-glycine gels (Thermo Fisher Scientific) and transferred onto PVDF membranes. Membranes were blocked with 5 % non-fat dry milk om PBST (0.05-0.1 % Tween-20) or Intercept Blocking Buffer (LicorBio), followed by incubation of primary antibodies diluted in the same buffer (1:1000) overnight at 4°C. Subsequently, standard protocol for imaging was carried out and all blots were imaged on a ChemiDoc Imaging System (BioRad). The primary antibodies used were rabbit monoclonal anti-TOP3B (abcam #ab183520), rabbit monoclonal anti-TDRD3 (Cell Signaling Technology #5942S), mouse monoclonal anti-FMRP (BioLegend #834602), rabbit monoclonal anti-vinculin (abcam #129002), rabbit polyclonal anti-SNRPA1 (proteintech #17368-1-AP), rabbit monoclonal anti-SF3B1 (Cell Signaling #14434), rabbit polyclonal anti-EFTUD2 (proteintech #10208-1-AP), rabbit polyclonal anti-DDX42 (proteintech #31211-1-AP) and rabbit monoclonal anti-GAPDH (Cell Signaling #2118S).

### R-loop detection by dot-blot

Detection of R-loop was carried out as previously described ^16,31^. HAP1 and HT1080 cells were lysed in TE buffer containing SDS and proteinase K overnight at 37°C, followed by phenol extraction and ethanol precipitation. The resulting gDNA was resuspended in TE buffer and digested using a cocktail of restriction enzymes (HindIII, SspI, EcoRI, BsrGI and XbaI, 30 U each), and treated with RNase T1 (2 U; Thermo Fisher Scientific #EN0542) and shortcut RNase III (2 U, NEB #M0245L). The treated DNA was purified by phenol extraction and ethanol precipitation again. Then a serial dilution of gDNA were spotted on a nitrocellulose membrane, UV-crosslinked (120 mJ/cm^2^), blocked with 5 % non-fat milk in PBST followed by incubation with mouse S9.6 antibody (1:500, Millipore Sigma #MABE1095) overnight at 4°C. Subsequently, standard protocol for imaging was carried out and the blots were imaged on a ChemiDoc Imaging System (BioRad).

### Total RNA sequencing

Total RNA was extracted using TRIzol reagent (Invitrogen, #15596026), followed by further purification using PureLink RNA Mini Kit (Invitrogen #12183018A) with DNase treatment (QIAGEN). RNA quality and quantity were analyzed with 2100 Expert (Agilent). RIN (the RNA Integrity Number) of all samples were above 8.0.

For HAP1 WT and *TOP3B-KO* cell lines, NEBNext rRNA Depletion Kit v2 (Human/Mouse/Rat) (NEB #E7400) and NEBNext Ultra II Directional RNA Library Prep Kit from Illumina (NEB #E7760) were used for library preparation. NEBNext Multiplex Oligos for Illumina (96 Unique Dual Index Primer Pairs, NEB, E6440) were used with 13 cycles of PCR amplification. The final 750 pM library was sequenced paired-end with dual index (101×8×8×101) using the Illumina NextSeq2000 P2 Reagents (200cycles) on the Illumina NextSeq2000 instrument.

### Differential gene expression and splicing analysis of RNA-sequencing data

The read quality of RNA-Seq data were assessed using FastQC (v0.11.9) (https://www.bioinformatics.babraham.ac.uk/projects/fastqc/) and MultiQC (v1.25.2) ^32^. The *TOP3BKO* RNA-Seq data for all the cell lines (HT1080, HCT116, and HAP1) were trimmed with Cutadapt (v4.4). The trimmed reads were mapped using STAR (v2.7.6a) ^33^ aligner with hg38 reference gencode v44 primary assembly genome sequence and v44 primary assembly comprehensive annotation files for human cell lines (HT1080, HCT116, K562, and HAP1). Binary Alignment (BAM) file operations were performed using SAMtools (v1.19.1) ^34^. The gene read count table obtained from STAR alignment was used to assess gene expression with FPKM (Fragments per Kilobase of Gene per Million Reads) values, which were estimated as follows:

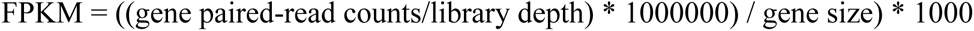

Aligned reads were used to perform differential splicing analysis with rMATS-Turbo tool (v4.3.0) ^35^ allowing novel event discovery with respect to the above-mentioned reference annotations. The alternative splicing events with ΔPSI ≥ 20, FDR ≤ 0.05, and gene FPKM ≥ 0.1 were determined to be significant hits in our screen. The transcript lengths compared across different ASE hit groups are representative of longest transcripts for the respective genes.

UCSC utility tool wigToBigWig (v4) ^36^ was used to generate bigWig binary signal files from wig files and the genome browser tracks were visualized using UCSC genome browser ^37^ and IGVtools (v2.19.1) ^38^.

### RT-PCR and RT-qPCR

Total RNA was extracted from the indicated cells using PureLink RNA Mini Kit (Thermo Fisher Scientific 12183018A), and cDNA was generated using RevertAid First Strand cDNA Synthesis Kit (K1621). RT-PCR was carried out with primers (MDM4-RT-PCR, sequence listed in Table S15) and with Q5 High-Fidelity 2X Master Mix (NEB, M0492S) for 34 cycles and resolved on a 8% native PAGE, stained with SYBR Gold Nucleic Acid Stain (Thermo Fisher Scientific, S11494) and imaged on an Amersham Typhoon biomolecular imager (Cytiva) and quantified with ImageQuant (Cytiva). The percentage spliced-in (Psi) for the exon of interest was calculated. RT-qPCR was carried out with primers specific for the transcripts containing exon 6 (MDM4-RT-qPCR-Ex6, Table S15) and primers for total transcripts (MDM4-RT-qPCR-All, Table S15), with PowerTrack SYBR Master Mix (Thermo Fisher Scientific, A46012) on a QuantStudio 5 Real-Time PCR Systems (Thermo Fisher Scientific). The relative levels of MDM4 transcripts containing exon 6 was then calculated referencing the level of total transcripts in each sample.

### Data and code availability

GEO accession codes for CRISPR screen and RNA seq data:

1. HAP1 CRISPR screen GEO accession code: GSE339256
2. HAP1 RNA-seq GEO accession code: GSE339257
3. HCT116 RNA-seq GEO accession code: GSE284535
4. HT1080 RNA-seq GEO accession code: GSE284536

## Results

### CRISPR screen reveal a role for TOP3B in the spliceosome pathway

To systematically define the functional roles of TOP3B, we performed a genome-wide CRISPR-Cas9 loss-of-function (LOF) screen in wild-type and *TOP3BKO* human HAP1 cells engineered to stably express *Streptococcus pyogenes* Cas9 (Fig. 1A and Fig. S1A). The data (Fig. S1B-D and S2) were analyzed using the MAGeCK computational package (Fig. 1A) to calculate Differential Beta Scores (ΔB, *TOP3BKO*-WT) for the 19k genes perturbed with the CRISPR KO library, measuring the relative fitness of each gene across the *TOP3BKO* vs. wild-type background (Fig. 1B and Table S1). To identify the cellular pathways functionally linked with TOP3B, we performed STRING network enrichment analysis for KEGG pathways with the genes exhibiting the strongest negative genetic interaction with TOP3B (ΔB ≤ -1, n = 147 genes, Fig. 2A). The top five cellular pathways functionally associated with TOP3B include spliceosome, ribosome, proteasome, RNA transport and RNA polymerase pathways (Fig. 2A and Table S2). Additional analysis with the Gene Ontology and UniProt pathways also showed a significant association between TOP3B and spliceosome/ribosome in the STRING network enrichment analysis (Table S3-S5), corroborating the KEGG pathways analysis.

**Figure 1.**
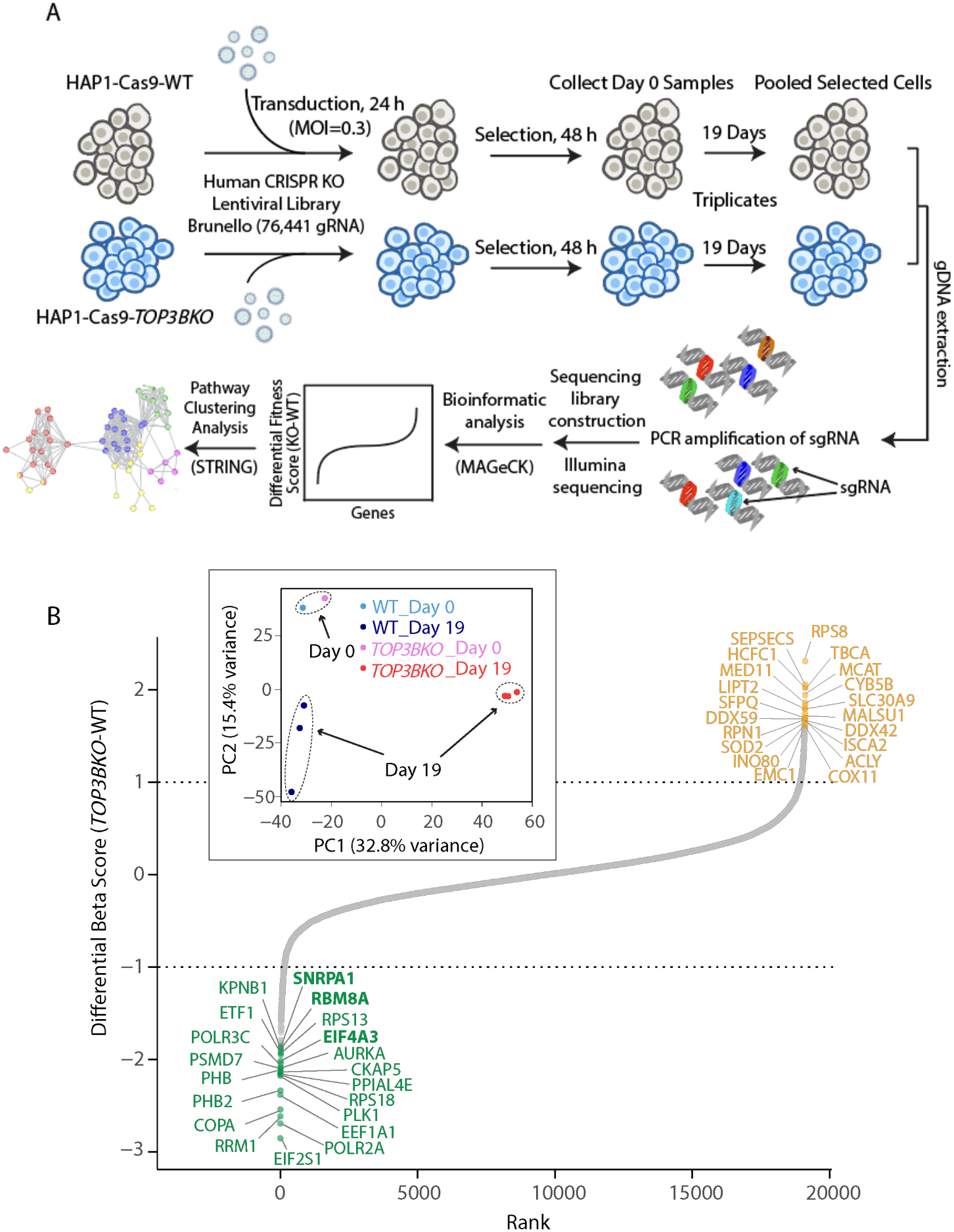
Genome-wide loss-of-function CRISPR-Cas9 screen: **(A).** Schematics of the screen setup. HAP1-Cas9 wild-type (WT) and *TOP3B* knockout (*KO*) cells were transduced with the Brunello Cas9 sgRNA gene KO library and cells were selected with puromycin for 48 hrs before the cells were pooled and maintained in triplicates at 400-fold library coverage until the end of the experiment. Genomic DNA was extracted from the population of cells for all samples and sequencing libraries were constructed and sequenced on the Illumina platform. MAGeCK computational analysis software was used to evaluate and rank the genes based on differential fitness scores, and the list of top genes were analyzed using STRING Enrichment Pathway Clustering Analysis. **(B).** The relative fitness of a given gene under *TOP3BKO* vs WT backgrounds is measured by its Differential Beta Score (ΔB, *TOP3BKO*-WT). Over 19,000 genes covered in the library are ranked by their ΔB values and plotted in ascending order. Genes with negative ΔB are negatively associated with TOP3B, also termed synthetic sick/lethal. Gene with positive ΔB are positively associated with TOP3B, also termed synthetic viable. The 20 most negatively associated genes and the 20 most positively associated genes are individually labeled, with the genes associated with the spliceosome pathway in bold. Inset: Principal Component Analysis of the next-generation sequencing results for all samples, including triplicates for both WT and *TOP3BKO* cells on Day 19.

**Figure 2.**
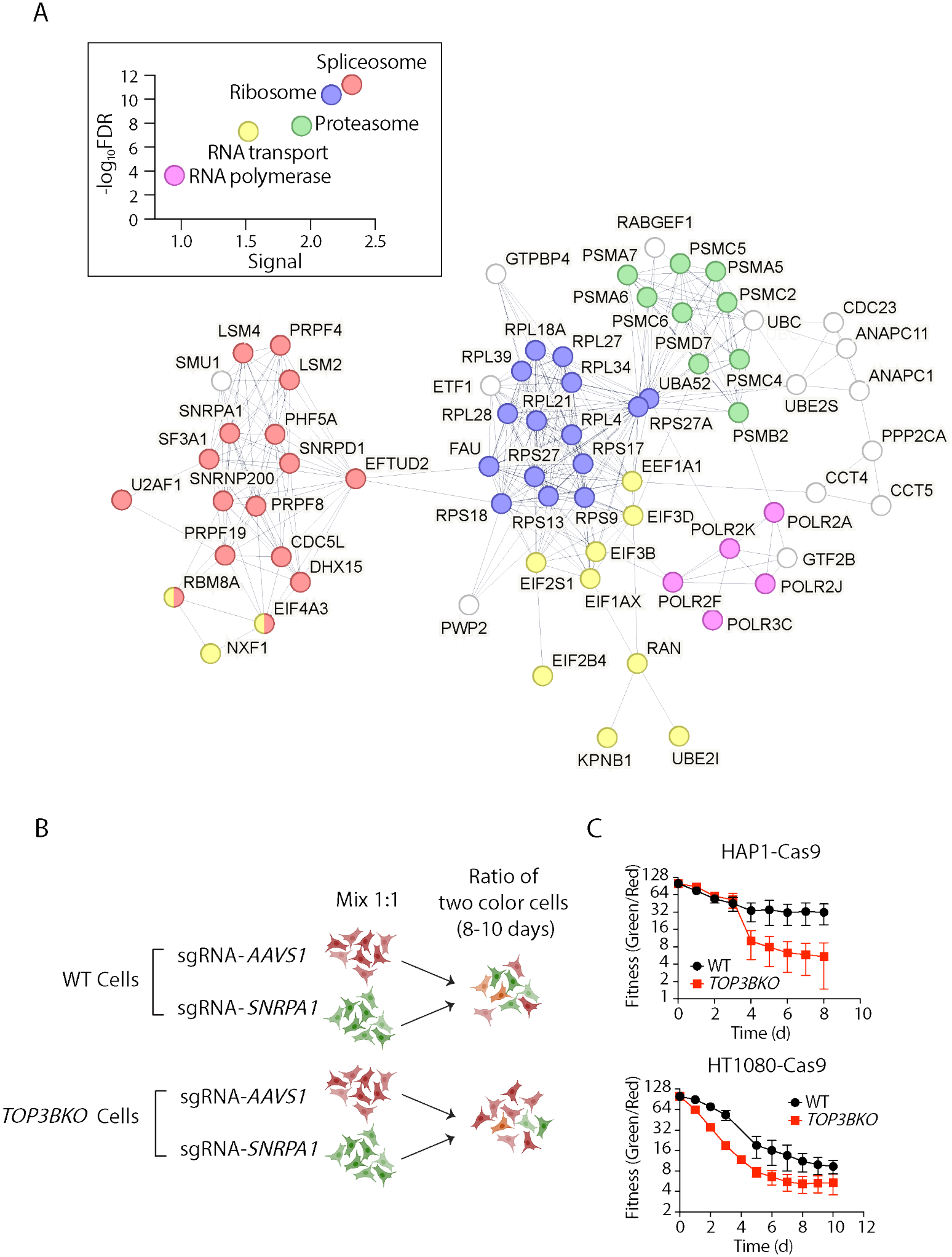
TOP3B functionally interacts with several KEGG cellular pathways, particularly the spliceosome, confirmed by the two-color competitive growth assay: **(A)**. STRING network enrichment analysis for KEGG pathways of the 147 genes that were most negatively associated with TOP3B (ΔB ≤ -1). The different pathway clusters listed in the inset are represented by different colors. Each pathway cluster is plotted in the inset based on its calculated Signal value vs False Discovery Rate (-log_10_FDR). (B). Schematic of the two-color competitive growth assay. The survival of SNRPA1-depleted GFP-labeled cells was compared to the control mCherry-labeled cells under either WT or *TOP3BKO* backgrounds. (C). The ratio of GFP-labeled over mCherry-labeled cells was quantified and plotted over time for both HAP1-Cas9 and HT1080-Cas9 cells, demonstrating the clear hypersensitivity of *TOP3BKO* cells to additional depletion of SNRPA1.

The spliceosome is a highly dynamic complex comprising ∼200 proteins and 5 snRNAs which orchestrates the splicing of nascent mRNA to produce mature mRNA ^39,40^. While no previous publication reported the need of a topoisomerase to modulate nucleic acid topology during the splicing process, our genetic screen demonstrates extensive functional associations between TOP3B and the spliceosome. To verify our finding, we repeated the CRISPR screen and obtained similar results (Table S6-S7). The STRING network enrichment analysis using the genes exhibiting negative genetic interaction with TOP3B in both datasets (ΔB ≤ -0.5, n = 154 genes, Table S8) found the same five pathways connected to TOP3B, with the spliceosome pathway showing the most significant connection (Fig. S3, Table S9). Varying the cutoff for ΔB values in a wide range did not change the results from the STRING network enrichment analysis in any significant way.

### Two-color competitive growth assays validate the genetic interaction between *TOP3B* and *SNRPA1*

To further validate our genetic screen results, we performed two-color competitive growth assays to evaluate the genetic interaction between *TOP3B* and *SNRPA1*, a core component of the U2 small nuclear ribonucleoprotein (snRNP) complex and one of the strongest negative genetic interactors of *TOP3B* (Fig. 1B). GFP-labeled cells expressing sgRNAs targeting *SNRPA1* were mixed with mCherry-labeled control cells expressing sgRNAs targeting the safe-harbor locus *AAVS1*(Fig. 2B). We then monitored the effect of SNRPA1 depletion in wild-type vs. *TOP3BKO* backgrounds by comparing the growth of green cells vs. red cells over time using live-cell fluorescence microscopy. Corroborating the CRISPR screen results, we observed that SNRPA1 depletion was more deleterious in the *TOP3BKO* background (Fig. 2C, Fig. S4A) for both the HAP1-Cas9 and HT1080-Cas9 cells. Using the same assay, we also validated the negative association between *TOP3B* and *POLR2A*, the major subunit of RNA polymerase II and another hit from our CRISPR screen (Fig. 1B and Fig. S4B).

### Co-IP-mass spectrometry reveals physical interactions between TOP3B and the spliceosome

To complement our genetic screen, we next characterized the physical cellular interactions of TOP3B by performing TOP3B co-immunoprecipitation followed by mass spectrometry (co-IP-MS) across five different human cell lines (HAP1, HCT116, HEK293, HT1080 and K562). Among the over 1600 pulled-down proteins across five cell lines, we found a small subset of proteins consistently interacting with TOP3B (Table S10). STRING network enrichment analysis of the 271 genes interacting with TOP3B in at least 4/5 cell lines showed the most extensive interaction with the spliceosome pathway (Fig. 3A, Table S11). TOP3B also showed strong physical interactions with the ribosome pathway (Fig. 3A, Table S11), consistent with recent reports ^4,21^. STRING network enrichment analysis of the genes interacting with TOP3B in 5/5 cell lines (n = 49) similarly showed extensive interactions between TOP3B and the spliceosome (Fig. S5, Table S12). These co-IP-MS experiments were conducted in the presence of benzonase, implying that TOP3B forms physical interactions with various core components of the spliceosome complex independent of the presence of nucleic acids.

**Figure 3.**
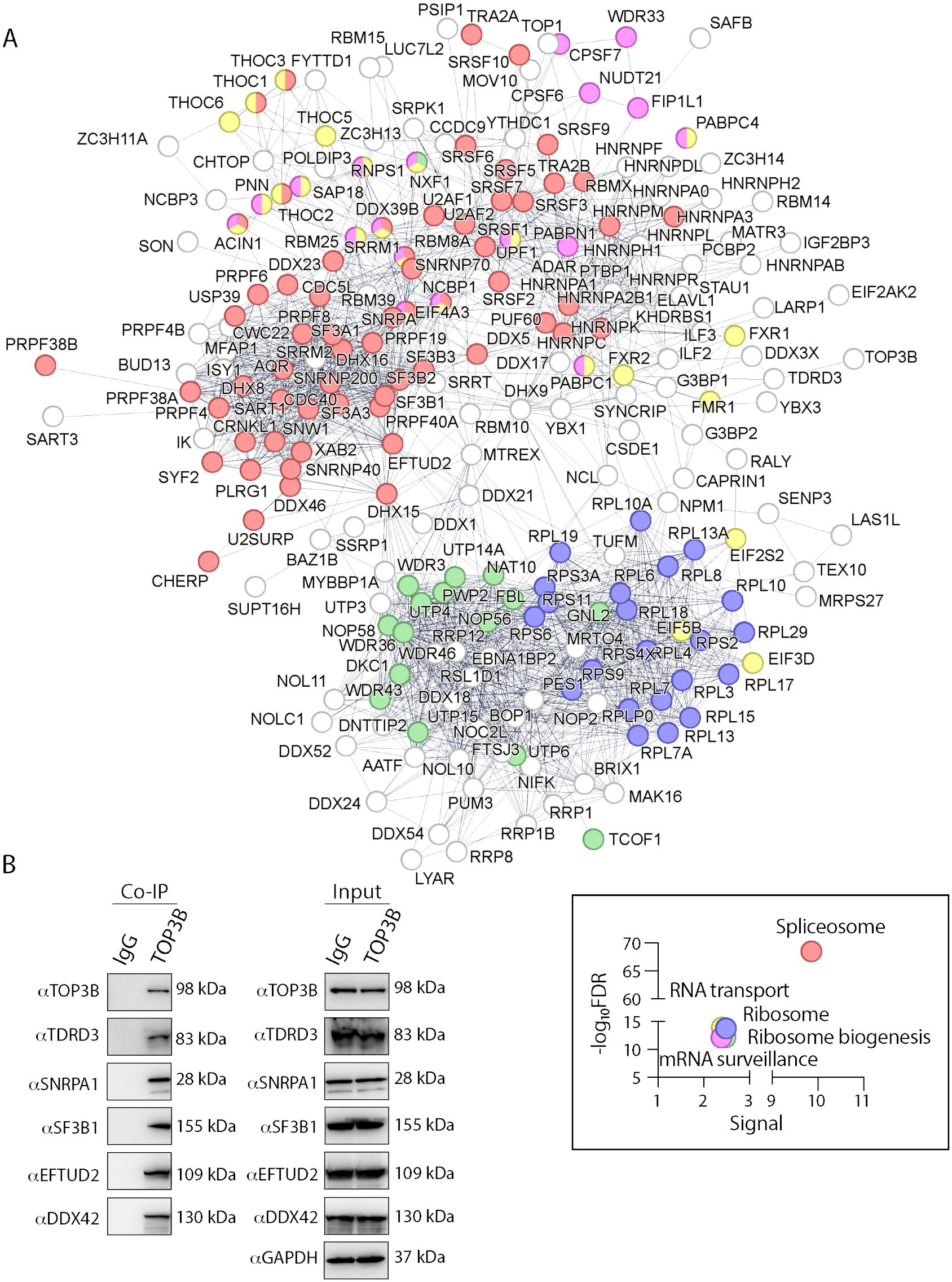
Co-immunoprecipitation-mass spectrometry established physical interactions between TOP3B and various components of the spliceosome: **(A)**. STRING network enrichment analysis for KEGG pathways of the 271 proteins pulled down in at least four out of five examined cell lines. The different pathway clusters listed in the inset (bottom right panel) are represented by different colors. Each pathway cluster is plotted in the inset based on its calculated Signal value vs False Discovery Rate (-log_10_FDR). **(B).** Co-IP with TOP3B antibodies in HAP1 cells followed by immunoblotting validated the physical interactions between TOP3B and several components of the spliceosome complex, including SNRPA1, SF3B1, EFTUD2 and DDX42 (left panel). The input samples served as loading controls (right panel).

Consistent with the proteomic data, physical interactions between TOP3B with selected components of the spliceosome were independently validated by TOP3B co-IP followed by immunoblotting in the presence of benzonase (Fig. 3B). Together, these results demonstrate that TOP3B physically associates with the spliceosome across diverse cellular backgrounds.

To further explore the relationship between TOP3B and the spliceosome, we mined gene mRNA expression data from multiple publicly available cancer cell line and tumor datasets through CellMiner, including CCLE, GDSC, NCI-60, Sarcoma CellMiner, ACC CellMiner, and SCLC TumorMiner (https://discover.nci.nih.gov/) ^41^. Across these independent datasets, the expression of *TOP3B* mRNA shows moderate positive correlations with multiple spliceosome components in different stages of the pre-mRNA splicing cycle (Fig. S6A-F). These observations provide additional support with the idea that TOP3B plays a role in the spliceosome pathway.

### Enhanced R-loops in the absence of SNRPA1 and TOP3B

TOP3B has been reported to mitigate the level of R-loops ^12,16,19^, which are DNA-RNA hybrid structures associated with numerous cellular processes ^42^. However, excessive R-loops can also hinder the same cellular processes ^18^. TOP3B is proposed to either relieve the negative supercoil in the DNA downstream of the transcription machinery or decatenate the entangled DNA/RNA strands at the site of R-loops ^16^. To investigate the impact of TOP3B on R-loop levels upon additional impairment of the spliceosome, we quantified R-loop levels under different genetic backgrounds in two different human cell lines.

As expected, *TOP3B* depletion led to a 1.6-fold increase in R-loop level, while the depletion of *SNRPA1* showed no change (Fig. S7). Remarkably, dual depletion of *TOP3B* and *SNRPA1* led to a ∼5-fold increase in R-loops both in the HAP1 and HT1080 cell lines (Fig. S7). It is unlikely that the significant increase of R-loops is the result of a simple artifact since the additional depletion of a different gene negatively associated with *TOP3B* (*POLR2A*, part of the RNA polymerase) led to the ablation of R-loops instead (Fig S7). One possibility is that R-loop resolution by TOP3B and the immediate processing of the RNA transcripts by the spliceosome are interconnected, and the double impairment of TOP3B and the spliceosome leads to an accumulation of R-loops. A second possibility is that TOP3B and the spliceosome function in a cooperative manner to process the RNA transcript as soon as the RNA molecule exits the transcription machinery, and the double impairment of TOP3B and the spliceosome leads to amplified complications in the splicing process.

### Splicing alterations in the absence of TOP3B

Given the interactions of TOP3B with the spliceosome, we examined the impact of TOP3B on pre-mRNA splicing. We analyzed RNA-sequencing data of wild-type and *TOP3BKO* HAP1-Cas9 cells using the rMATS-Turbo, which identifies differential alternative splicing (AS) events from replicate RNA-sequencing datasets (Fig. S8A, Table S13). Differentially spliced events were detected across all five major types of AS, including cassette exons, mutually exclusive exons, alternative 5′ or 3′ splice sties and retained introns (Fig. 4A-B). Yet, we found that lack of TOP3B results both in gains and losses of different specific splicing events (Fig. 4C), suggesting that TOP3B does not function simply as a positive or a negative regulator of splicing.

**Figure 4.**
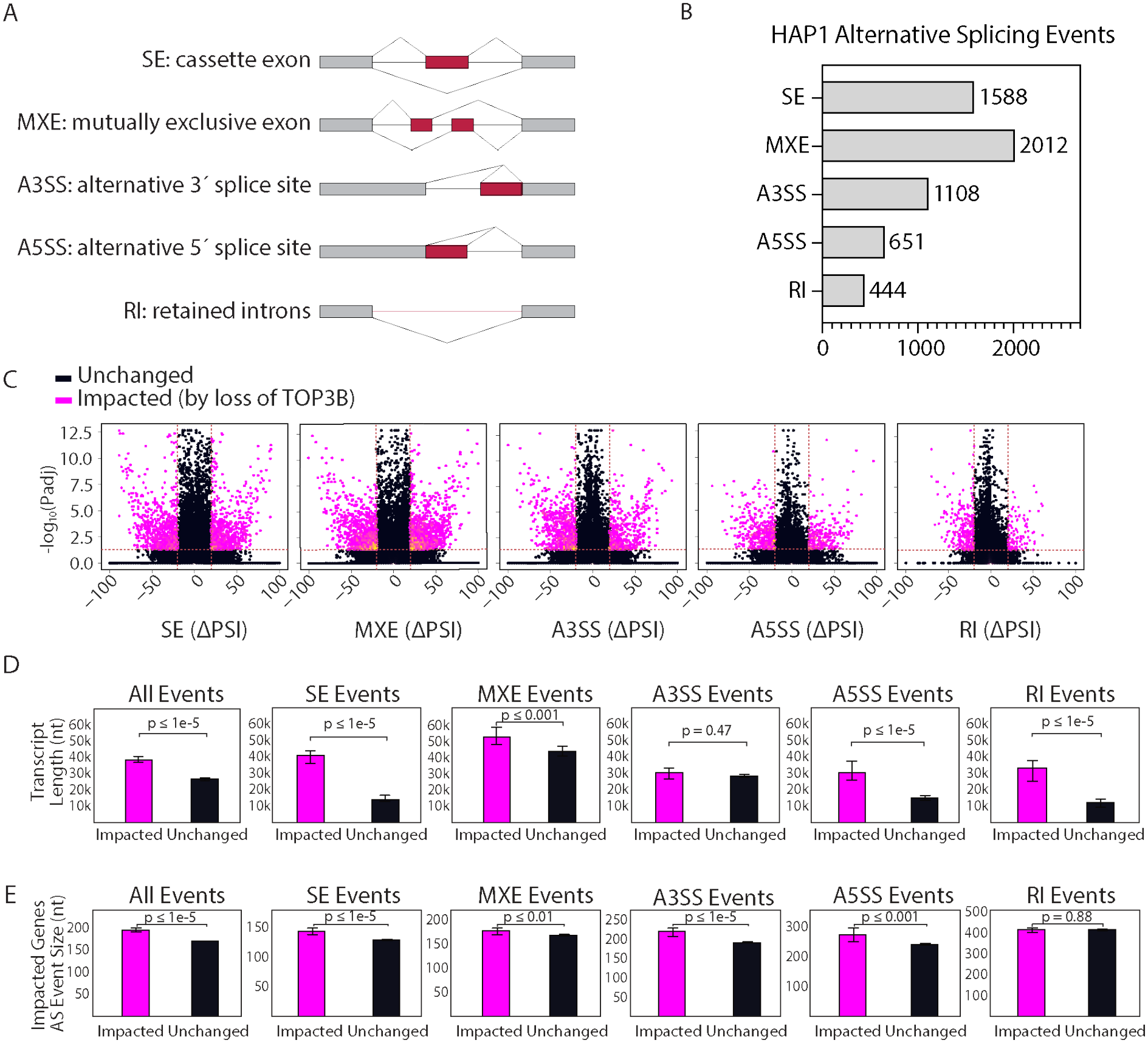
Analysis of the impact of TOP3B on alternative splicing patterns in HAP1-Cas9 cells: **(A).** Diagram of the five categories of alternative splicing events. **(B).** Lack of TOP3B in HAP1-Cas9 cells led to thousands of alternative splicing events, listed for each of the five different categories. Only events with at least 20% change in splicing (percent spliced in, PSI) and an adjusted p-value ≤ 0.05 were considered. Genes with low expression (FPKM ≤ 0.1) were excluded from analysis. **(C).** Scatter plots representing the impact of loss of TOP3B on different alternative splicing events, for combined all events and for each of the five different AS categories. Events with changes in PSI ≥ 20% and an adjusted p-value ≤ 0.05 are shown in magenta and considered “Impacted” events. “Unchanged” events are shown in black. **(D).** Bar graphs representing the median lengths of transcripts for “Impacted” vs “Unchanged” genes for combined all events and for each of the five different categories of AS events. Error bars represent the 95% confidence interval, and Mann Whitney U was used to calculate the p values. **(E).** Bar graphs compared the median lengths/sizes of the exons/introns between “Impacted” and “Unchanged” AS events within impacted genes. AS events in genes that do not exhibit any change upon loss of TOP3B are excluded from this analysis. Calculated median lengths/sizes for combined all events and for each of the five different categories of AS events were shown. Error bars represent the 95% confidence interval, and Mann Whitney U was used to calculate the p values.

Remarkably, the transcripts that were impacted by the loss of TOP3B were 31% longer (∼ 39k nt) than the transcripts that were unchanged (∼ 29k nt), suggesting that TOP3B is preferentially involved in the splicing of long RNA transcripts (Fig. 4D). To eliminate biases due to different expression levels and other factors, we analyzed only the exons/introns within genes impacted by the loss of TOP3B, and we found the impacted exons/introns to be ∼15% longer than the unchanged exons/introns in the same transcript (Fig. 4E). Results were consistent when we considered lengths of all exons/introns in all genes (Fig. S8B).

Further analysis revealed that lack of TOP3B induces both gains and losses of different specific splicing events regardless of transcript or exon/intron lengths (Fig. S8C-E). Additional RNA-sequencing analyses using isogenic wild-type and *TOP3BKO* HT1080 and HCT116 cell lines to assess the impact of TOP3B on AS confirmed abundant changes in AS across all splicing categories (Fig. S9, Table S14).

To validate the change in AS pattern detected by the RNA-sequencing analysis, we examined the AS event of exon 6 in *MDM4*, exclusion of which gives rise to a truncated protein product ^43^. Expression of truncated MDM4 is higher in thyroid tumors and serves as an indication of poor prognosis for patients with soft-tissue sarcomas ^44,45^. We found the absence of TOP3B results in elevated levels of *MDM4* transcripts excluding exon 6 (Fig. 5A), which was validated by RT-PCR analysis in two human cell lines (Fig. 5B). We also developed an RT-qPCR method to quantitatively assess the level of splicing for exon 6 in *MDM4* (Fig. 5C), which confirmed that lack of TOP3B led to exclusion of exon 6 of *MDM4* in two independent *TOP3BKO* clones in HT1080 (Fig. 5D) as well as in HAP1 cells (Fig 5E). These results demonstrate that TOP3B is a cellular regulator in pre-mRNA splicing and that TOP3B deficiency leads to widespread pre-mRNA splicing changes across all AS categories.

**Figure 5.**
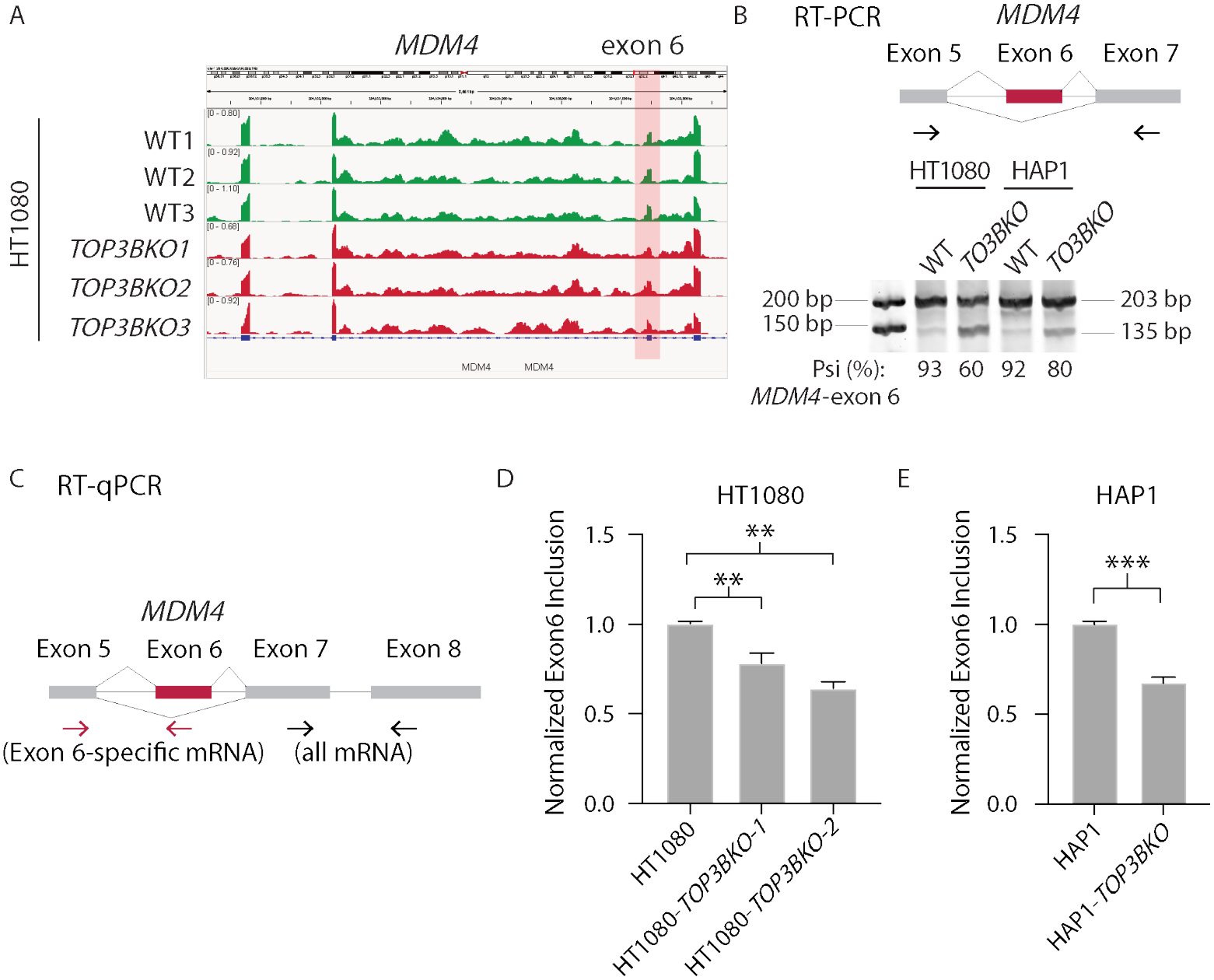
Loss of TOP3B led to exclusion of *MDM4*-exon 6: **(A).** Genome browser tracks of the region encompassing exon 6 of *MDM4*. Green traces represent the HT1080-WT cells and red traces represent the HT1080-*TOP3BKO* cells in triplicates. **(B).** RT-PCR validation of the exclusion of exon 6 of *MDM4* upon loss of TOP3B in both HT1080 and HAP1 cells. The locations of the primers are indicated in the diagram. The PCR products of mRNA containing and excluding exon 6 are 203 bp and 135 bp, respectively. The bands were quantified and the percentage spliced-in (Psi) for exon6 of *MDM4* is listed below each sample. **(C).** An RT-qPCR method was used to quantitatively assess the level of splicing for exon 6 in *MDM4*, with the locations of the primers indicated in the diagram. The pair of primers in red spanning exon 5 and 6 specifically amplifies the *MDM4* mRNA containing exon 6, and the pair of primers in black spanning exon 7 and 8 amplifies all *MDM4* mRNA molecules. **(D).** The levels of *MDM4* mRNA containing exon 6 in HT1080-WT and two independent *TOP3BKO* clones, obtained from RT-qPCR, normalized to the HT1080-WT samples, set as 1. Error bars represent SEM (n ≥ 6). **P ≤ 0.01 (two-tailed Mann Whitney test). **(E).** Same as in D, but for HAP1 cells. Error bars represent SEM (n = 8). ***P ≤ 0.001 (two-tailed Mann Whitney test).

## Discussion

TOP3B has been reported to play a role in genome stability, chromatin modulation, transcription, R-loop mitigation, RNA stabilization and protein translation ^12,13,15–17,21,22,46^. It is challenging to understand how this broad-ranging set of processes are connected by TOP3B function. The dual DNA/RNA biochemical activities of TOP3B further increase the level of complexity because the impact of TOP3B on each cellular process can be due to TOP3B activity on either DNA, RNA or both. Furthermore, it is critical yet difficult to determine which cellular processes directly require TOP3B, and which processes suffer from the loss of TOP3B due to secondary effects. Our genetic screen showed that TOP3B is extensively associated with the spliceosome, and that cells lacking TOP3B are hypersensitive to further impairment of the spliceosome complex. One explanation is that the lack of TOP3B hinders the RNA splicing process in a way where further destabilization of the spliceosome complex becomes detrimental for the cells.

While the CRISPR screen revealed a functional association between TOP3B and the spliceosome, it does not distinguish between primary and secondary effects of TOP3B on the spliceosome. It is possible that TOP3B actively participates in the process of RNA splicing by cleaving and rejoining the RNA transcripts or the single-stranded segment of DNA at the R-loop junctions ^16^. Alternatively, TOP3B could have secondary effects on RNA splicing by inhibiting an upstream pathway. The direct physical interactions of TOP3B and the spliceosome revealed by the co-IP-MS analyses suggest that TOP3B likely actively participates in the process of RNA splicing, although we cannot completely rule out secondary effects. Our findings from both the CRISPR screen and the co-IP-MS are summarized in Figure S10. They show that TOP3B forms numerous direct physical interactions with components of the spliceosome as the spliceosome undergoes several re-configurations through the splicing cycle [compiled from ^39,47–55^]. The functional interaction network revealed by the CRISPR screen shows that TOP3B both negatively and positively associated with components of the spliceosome throughout different stages of the splicing cycle. In some cases, different genes of the same subcomplex showed opposing functional associations with TOP3B, suggesting the regulation mechanism of the spliceosome pathway by TOP3B is far from straightforward.

Structural studies of the spliceosome have shown that for the junctions of the two neighboring exons to become spliced together, the intervening intron region likely must undergo extensive contortion and conformational change to prepare for the two consecutive nucleophilic transesterification reactions ^51,52,55^. The topology of the RNA during splicing could potentially require topoisomerase to resolve tangles and knots. Furthermore, the spliceosome commonly begins with the removal of introns while the RNA polymerase is still actively transcribing the remainder of the gene, and the two macro-molecular machineries concurrently operating on the same piece of RNA likely further enhances its topological complexity ^56,57^. Surprisingly, TOP3B enhanced the splicing of some AS events while it suppressed others. A recent study in *Drosophila m.* reported similar AS defects in Top3β-null flies ^22^, and comparable effects were also observed in the brain tissues of Top3β-null mice (personal communication, Dr. Weidong Wang). Future studies on the mechanism of RNA splicing regulation by TOP3B will help to answer why TOP3B predominantly impacts longer exons/introns and what other factors affect the balance between enhancing and inhibiting a particular RNA splicing event.

Approximately 97% of all human genes undergo splicing and individual genes contain on average 7.8 introns. Alternative splicing (AS) occurs in 95% of all genes, extensively contributing to the functional diversity of the proteome, and 15 to 35% of hereditary human diseases are due to splicing errors, increasingly linked to neurodegenerative diseases, cancer and immune dysfunctions ^49,58,59^. Among the altered AS events identified in the RNA-sequencing analysis of *TOP3BKO* cells, we investigated *MDM4*, an oncogene with 8 reported isoforms ^43^, where the lack of TOP3B promoted the exclusion of the *MDM4* exon 6. Interestingly, inhibiting the process of splicing, depleting components of the spliceosome, or nucleolar stress all promoted the expression of the truncated *MDM4* variant ^60–62^. These results demonstrate the potential ramifications of RNA splicing pathway dysregulation due to lack of TOP3B.

In addition to the spliceosome pathway, our analyses reveal extensive connections between TOP3B and the ribosome, RNA transport, RNA polymerase and proteasome pathways. In agreement with the findings of our genetic screen, TOP3B has been shown to physically interact with polyribosomes and a population of mRNA ^2–4,21–24^. It is possible that TOP3B participates in multiple stages of RNA biogenesis, transport and translation, all the while remaining associated with the RNA molecules shuttling to various cellular locations. Combined, our CRISPR screen and co-IP-MS data offered important insight into the functional role of TOP3B and revealed a novel connection to the spliceosome pathway.

## Author contributions

Research conception and design: SNH and YP. Writing: SNH with input from all authors. CRISPR screen and data analysis: SNH, KA, MA and AD. Two-color competitive growth assays: SNH. Co-IP-mass spectrometry: SS, TKM and LMJ. Immunoblotting: SS and SNH. R-loop detection: SS. RNA-sequencing and analysis: SS, AKB and TGP. RT-PCR and RT-qPCR: SNH.

