## Supplemental Information for "CRISPR Screen Identifies TOP3B as a Key Regulator in RNA Splicing"


Sourav Saha[1,5#], Anjali Dhall[1#], Amit K. Behera[2#], Keli Agama[1], Tapan K. Maity[3], Lisa M. Jenkins[3], Michael Aregger[4], Thomas Gonatopoulos-Pournatzis[2], Yves Pommier[1*] and Shar-yin N. Huang[1*]

[1]Laboratory of Molecular Pharmacology, Developmental Therapeutics Branch, Center for Cancer Research, National Cancer Institute, NIH, Bethesda, MD 20892, USA

[2]RNA Biology Laboratory, Center for Cancer Research, National Cancer Institute, NIH, Frederick, MD 21702, USA

[3]Laboratory of Cell Biology, Center for Cancer Research, National Cancer Institute, NIH, Bethesda, MD 20892, USA

[4]Molecular Targets Program, Center for Cancer Research, National Cancer Institute, NIH, Frederick, MD 21702, USA

[5]Department of Pharmacology and Physiology, University of Maryland, School of Medicine, Baltimore, MD 21201, USA (current affiliation)

[#] These authors contributed equally to the study.

[*] Corresponding authors: shar-yin.huang@nih.gov; pommiery@nih.gov

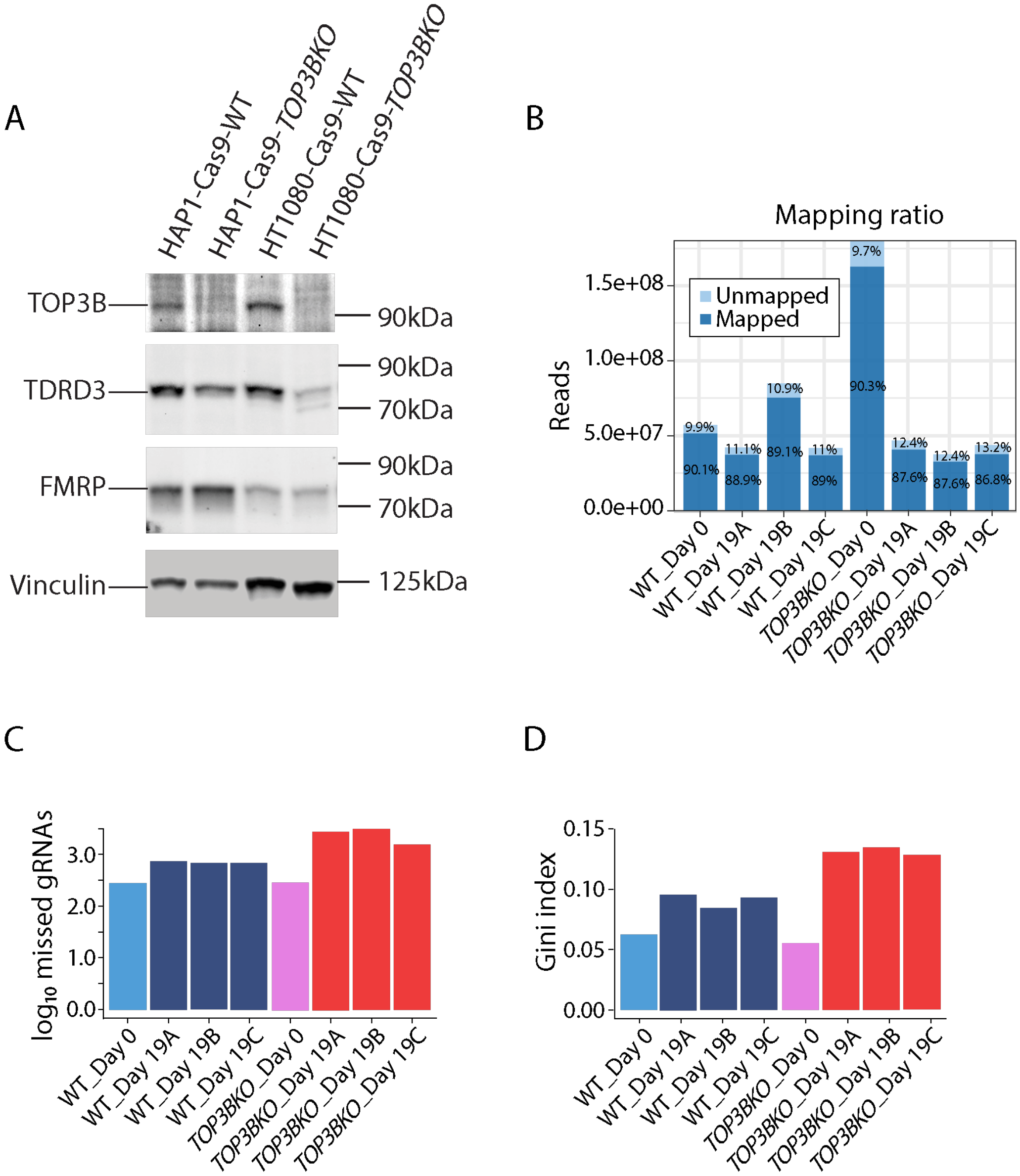



**Figure S1. Genome-wide loss-of-function CRISPR-Cas9 screen: (A).** Immunoblotting of the cell lines employed in the CRISPR-Cas9 screen to verify the deletion of *TOP3B* in HAP1-Cas9 and HT1080-Cas9 cells. **(B).** Bar graph showing the number of next-generation sequencing reads for each sample in the CRISPR screen. Dark blue bars represent the mapped reads, and the light blue bars represent the unmapped reads, with the ratio of unmapped vs mapped reads (in %) indicated for each sample. The lowest mapping rate is 86.8%. **(C).** The number of total missed gRNAs in each sample is plotted for each sample. Light and dark blue bars represent the HAP1-Cas9- wild-type (WT) cells and the light and dark red bars represent the HAP1-Cas9-*TOP3B* knockout (*KO*) cells. **(D).** Gini index is a measure for the evenness of sgRNA read counts for each sample. Light and dark blue bars represent the HAP1-Cas9-WT cells, and the light and dark red bars represent the HAP1-Cas9-*TOP3BKO* cells. All samples showed Gini index value of <0.15, indicative of high degree of evenness for all samples, particularly the samples from Day 0.

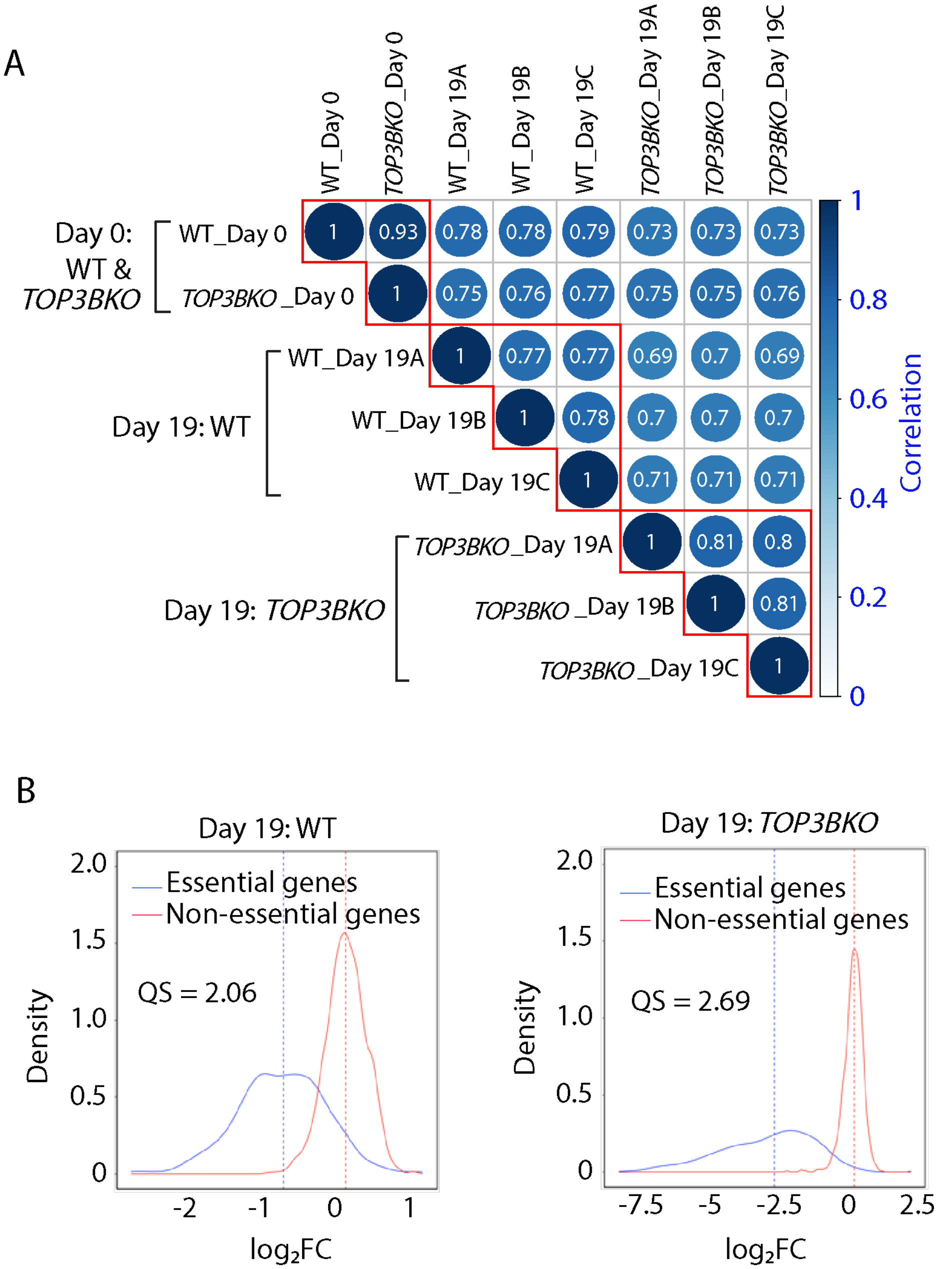


**Figure S2. Genome-wide loss-of-function CRISPR-Cas9 screen data quality control: (A).** Pair-wise sample correlation for all possible sample pairs. Bar on the right shows the color gradient corresponding to the degree of correlation. **(B).** Comparison of essential and non-essential gene pools for HAP1-Cas9-WT (left panel) and HAP1-Cas9-*TOP3BKO* (right panel) cells on day 19. Only genes with > 100 normalized counts on day 0 were included in the analysis, and both WT and *TOP3BKO* samples showed clear delineation of the two gene pools on Day 19, with the respective QS of 2.06 and 2.69.

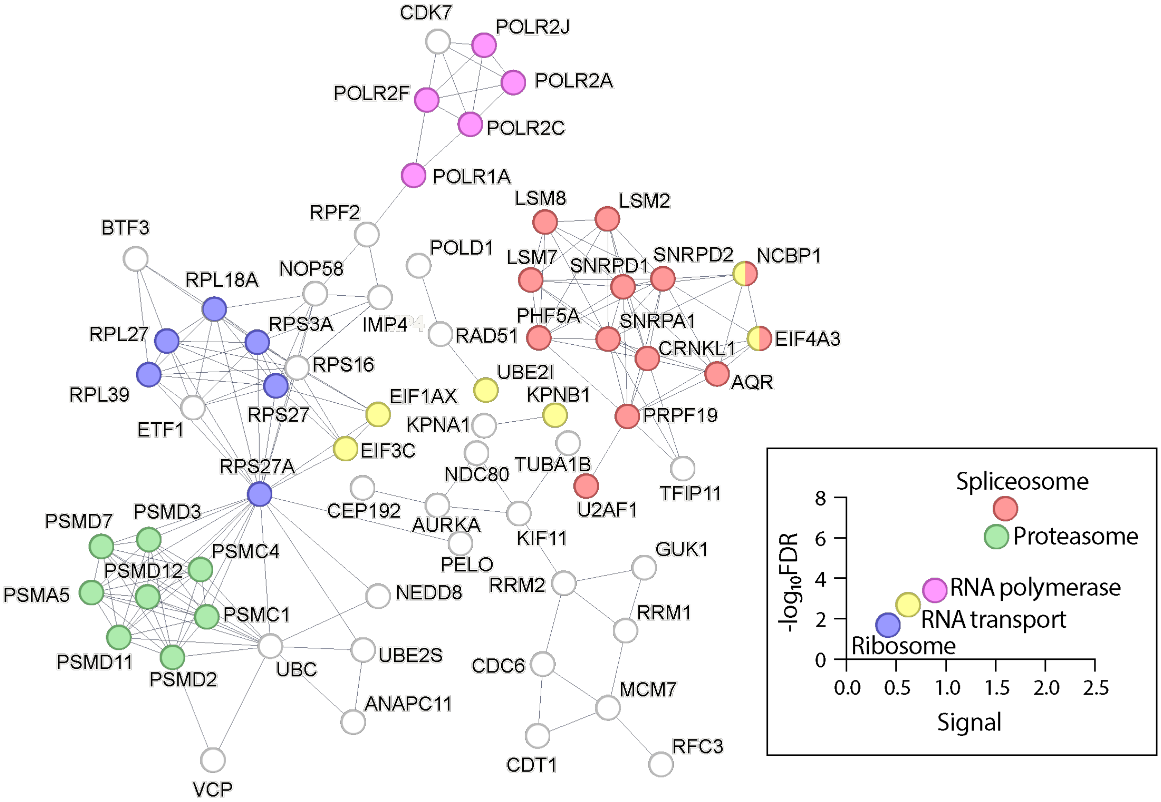


**Figure S3. Comparison of results from two independent CRISPR screens: (A).** We compared results from two independent loss-of-function CRISPR screens and compiled the genes that showed negative associations with TOP3B in both data sets ($\Delta B \leq -0.5$, n = 154 genes). STRING network enrichment analysis for KEGG pathways of these genes is shown and the different pathway clusters are represented by different colors. Each pathway cluster is plotted in the inset based on its calculated Signal value vs False Discovery Rate ($-\log_{10}$FDR).

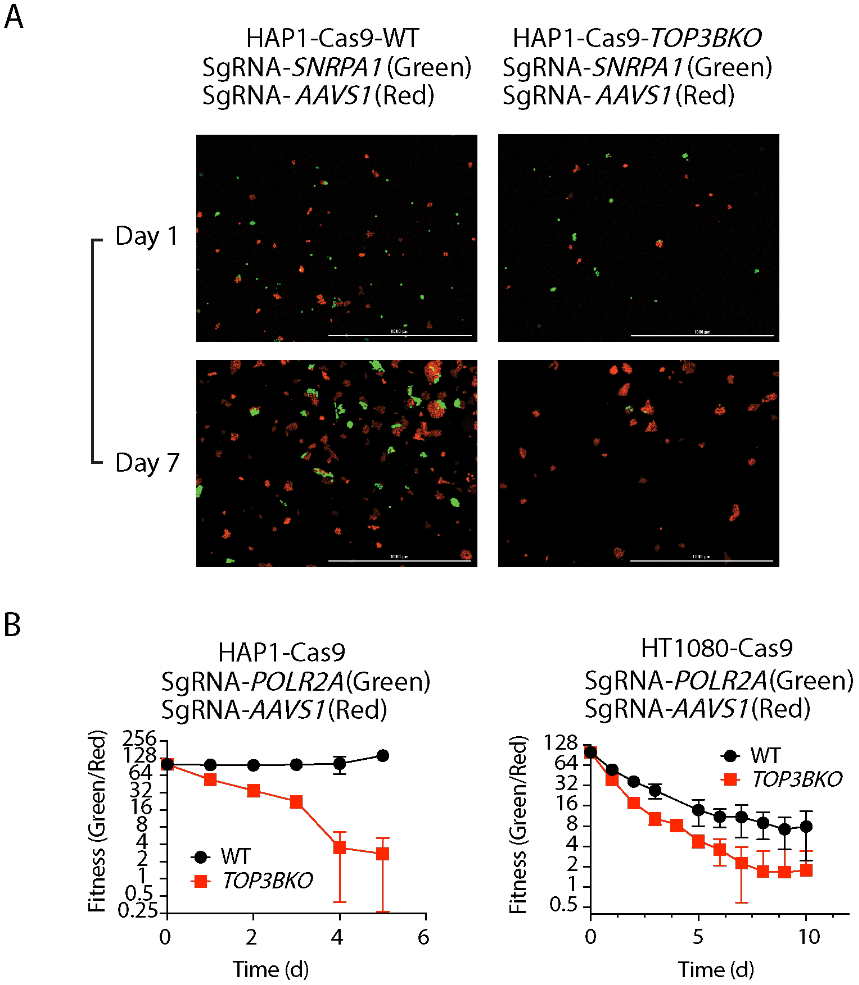


**Figure S4. Two-color competitive growth assays: (A).** Representative live-cell fluorescent microscopy images of the 1:1 mixture of cells at different time. On Day 1, the population of GFP-labeled cells and mCherry-labeled cells were comparable. On Day 7, the population of GFP-labeled cells was selectively diminished under the *TOP3BKO* background, indicating that *TOP3BKO* cells are hypersensitive to additional depletion of SNRPA1. **(B).** Using the same assay, we validated the negative association between *TOP3B* and *POLR2A* revealed by the CRISPR genetic screen. *TOP3BKO* cells were hypersensitive to additional depletion of POLR2A in both HAP1-Cas9 and HT1080-Cas9 cells.

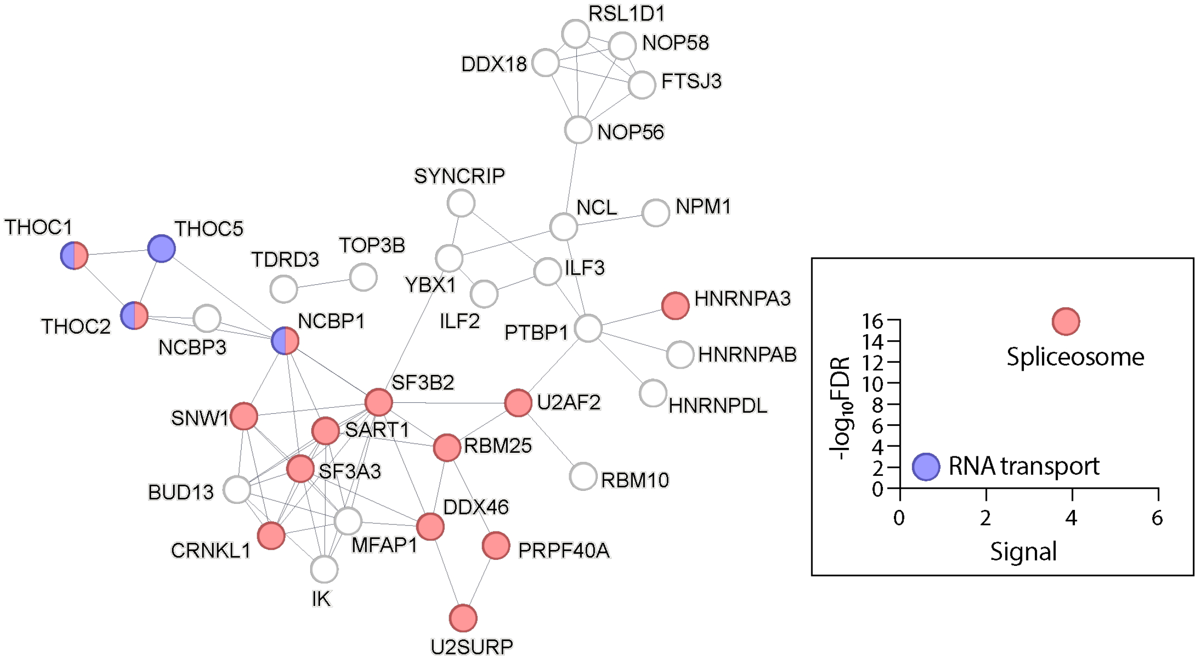


**Figure S5. Co-immunoprecipitation-mass spectrometry established physical interaction between TOP3B and the components of the spliceosome:** STRING network enrichment analysis for KEGG pathways of the 49 proteins pulled down in all five examined cell lines, where 14 out of 49 proteins were involved in the spliceosome pathway. The different pathway clusters listed in the inset (bottom right panel) are represented by different colors. Each pathway cluster is plotted in the inset based on its calculated Signal value vs False Discovery Rate (-$log_{10}$FDR).

A

### Correlation of TOP3B and SF1 (E Complex)

#### CCLE (Broad-MIT)

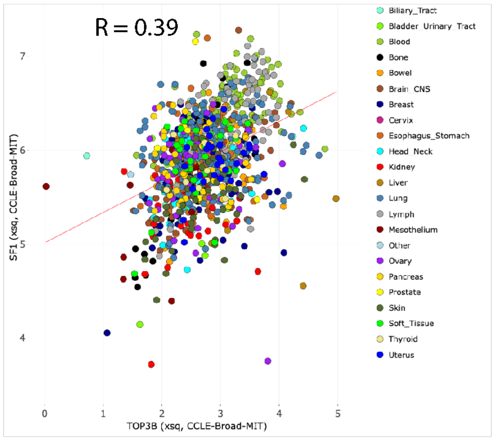


#### GDSC (MGH-Sanger)

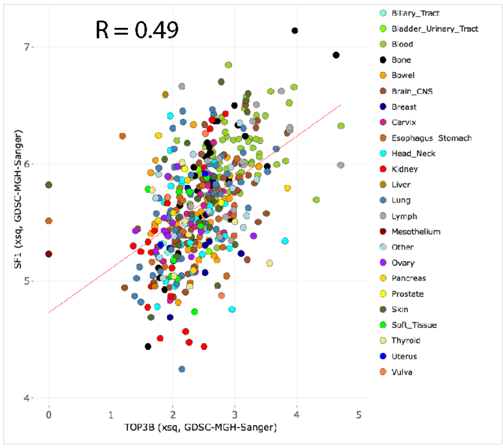


#### NCI-60

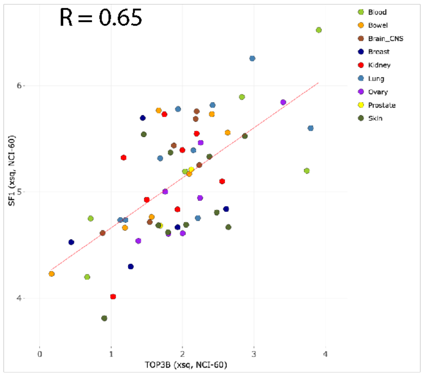


#### Sarcoma CellMiner (NCI)

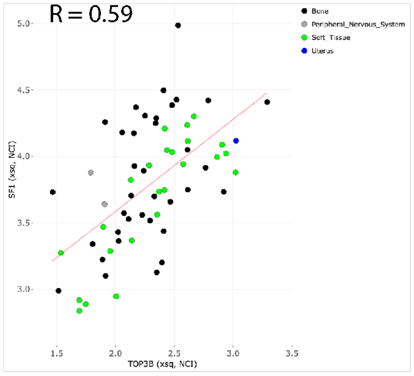


#### ACC CellMiner (NCI)

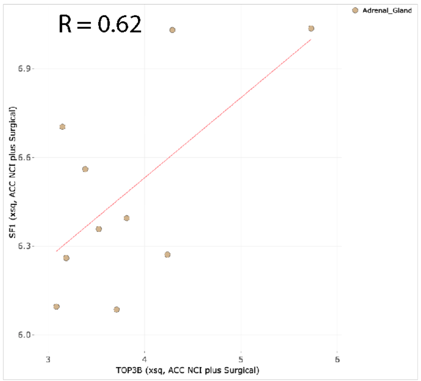


#### SCLC TumorMiner (NCI)

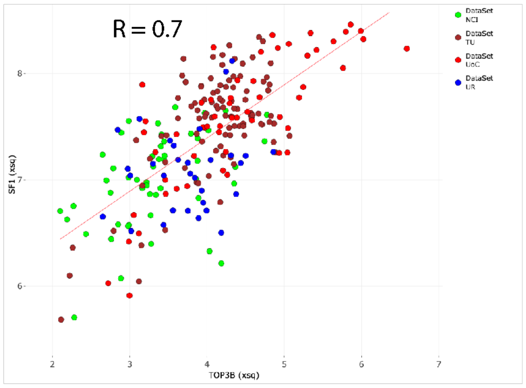

B

### Correlation of TOP3B and SNRNP70 (U1 snRNP Complex)

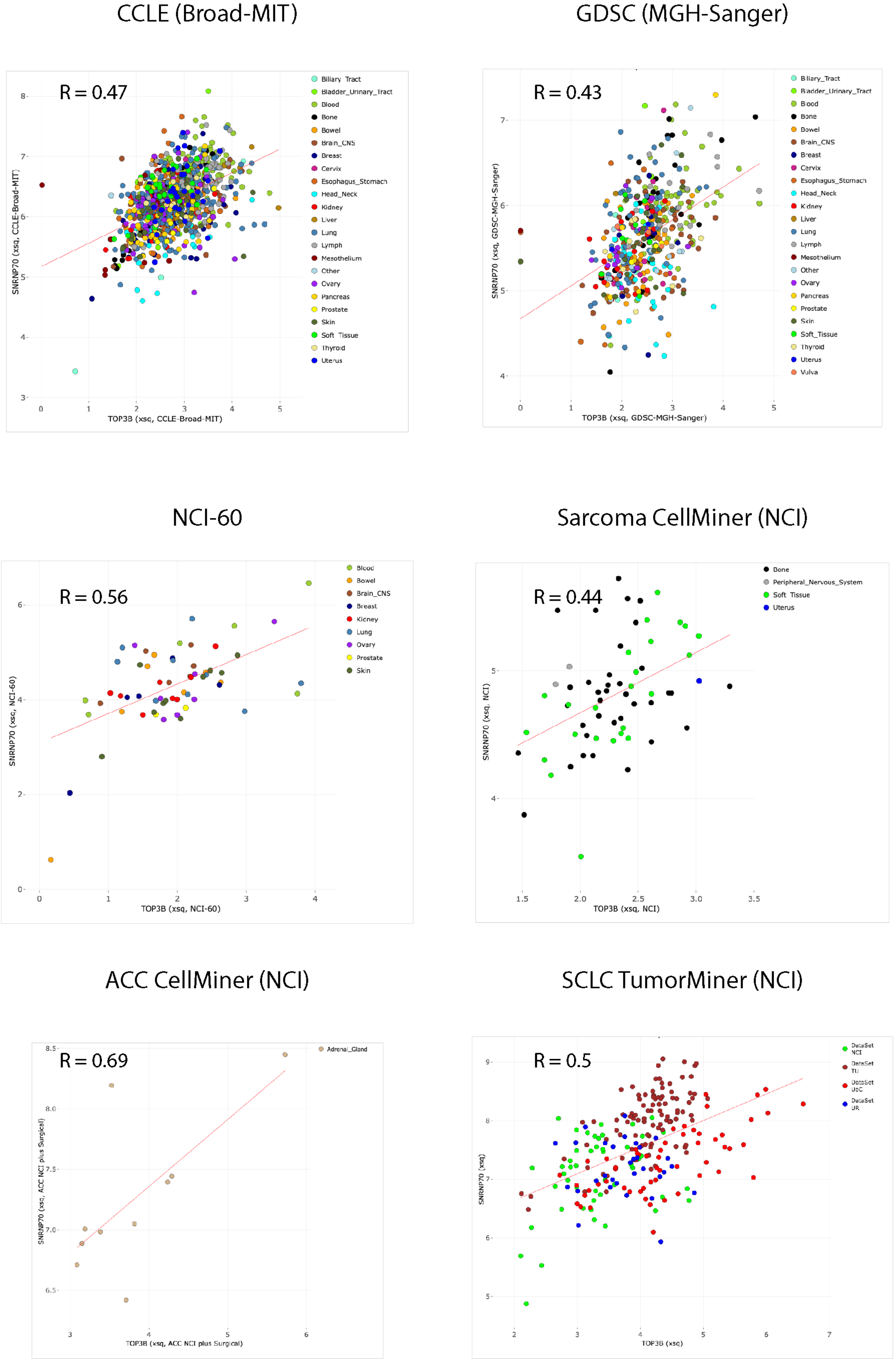

### C Correlation of TOP3B and SF3A1 (U2 snRNP Complex)

#### CCLE (Broad-MIT)

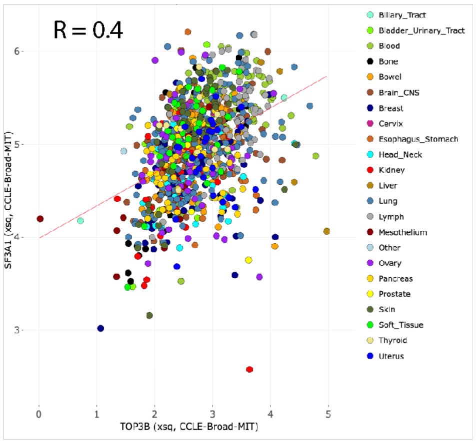


#### GDSC (MGH-Sanger)

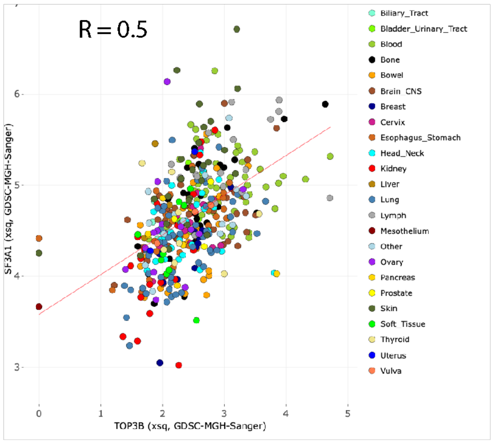


#### NCI-60

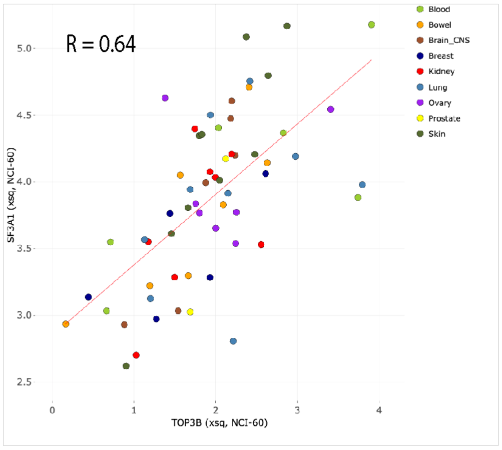


#### Sarcoma CellMiner (NCI)

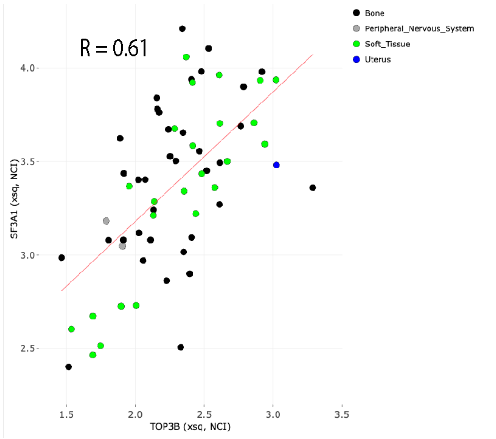


#### ACC CellMiner (NCI)

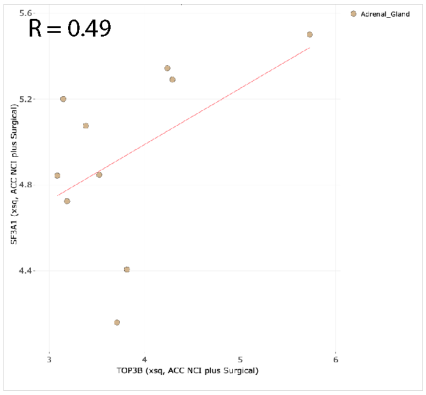


#### SCLC TumorMiner (NCI)

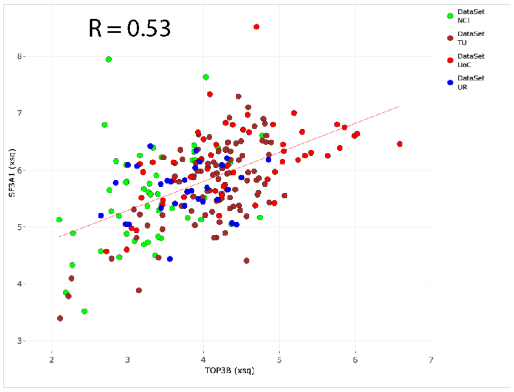

### D Correlation of TOP3B and SNRNP200 (U5 snRNP Complex)

#### CCLE (Broad-MIT)

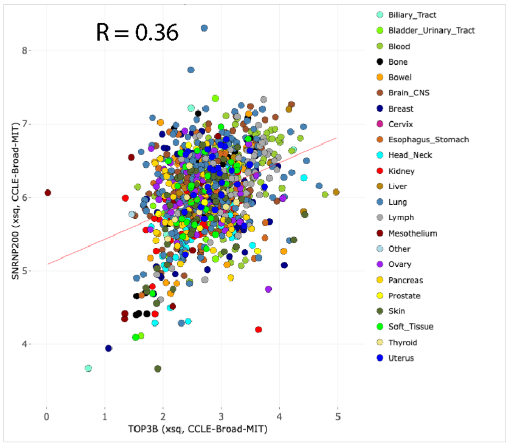


#### GDSC (MGH-Sanger)

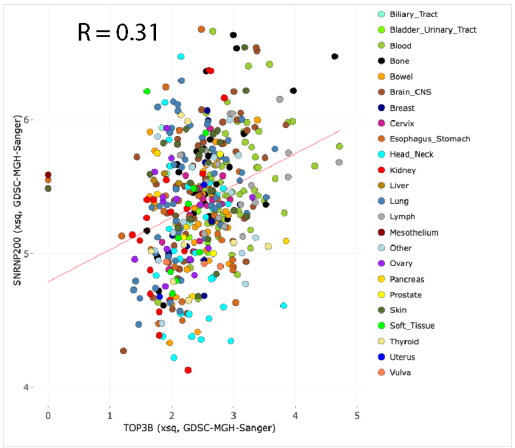


#### NCI-60

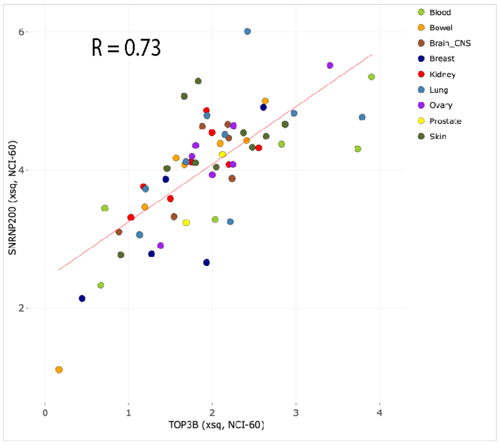


#### Sarcoma CellMiner (NCI)

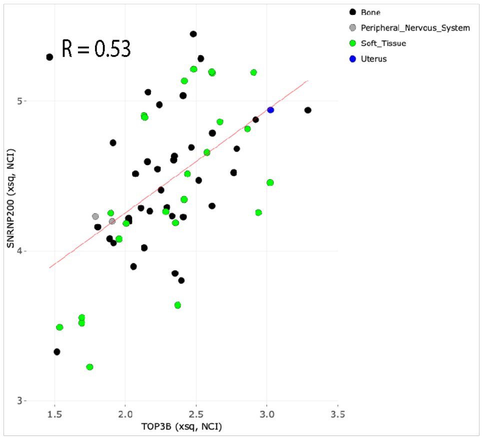


#### ACC CellMiner (NCI)

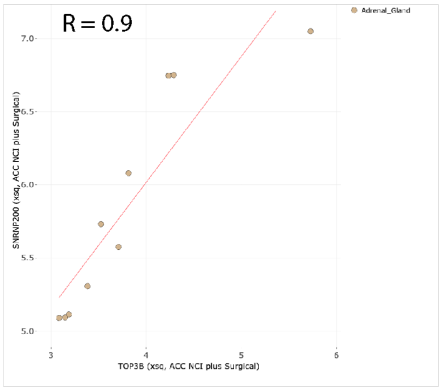


#### SCLC TumorMiner (NCI)

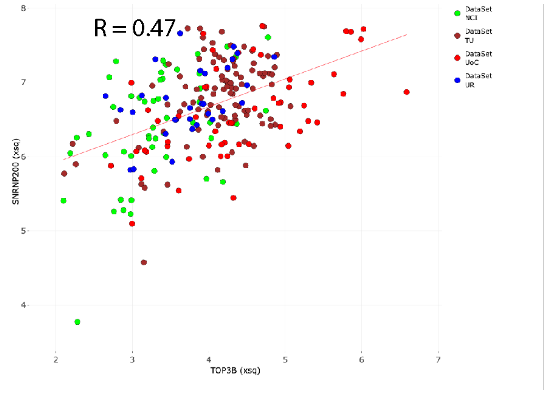

E

### Correlation of TOP3B and DHX15 (ILS Complex)

#### CCLE (Broad-MIT)

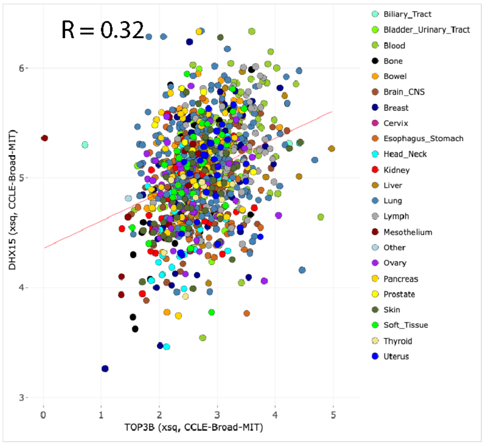


#### GDSC (MGH-Sanger)

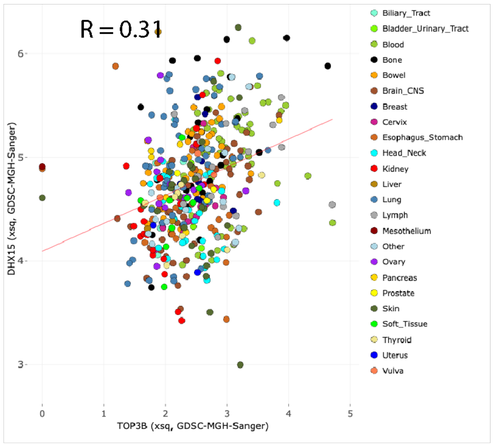


#### NCI-60

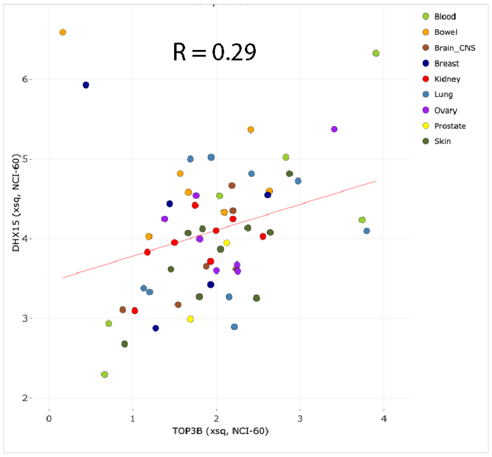


#### Sarcoma CellMiner (NCI)

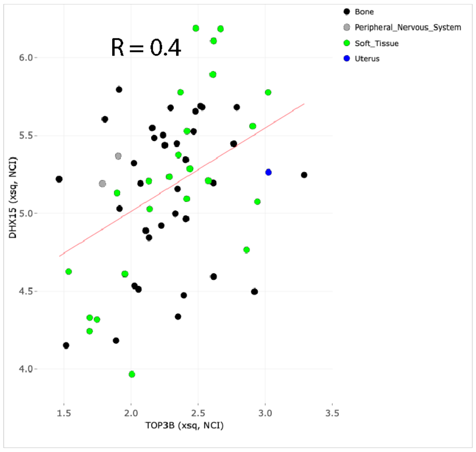


#### ACC CellMiner (NCI)

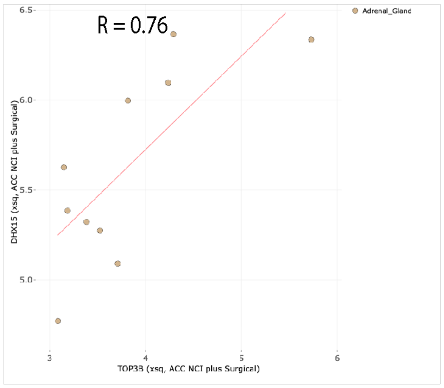


#### SCLC TumorMiner (NCI)

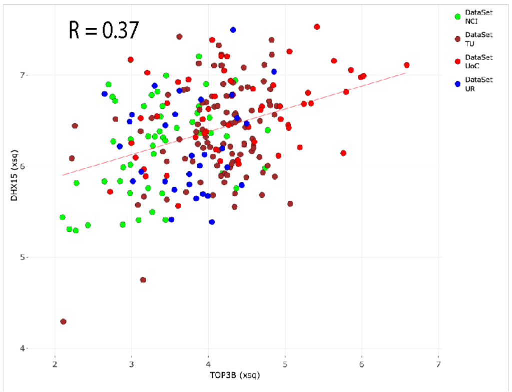

F

### Correlation of TOP3B and SRRM2 ($B^{act}$, C, P and ILS Complex)

#### CCLE (Broad-MIT)

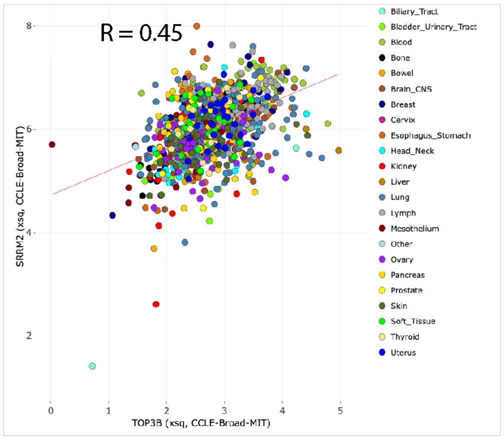


#### GDSC (MGH-Sanger)

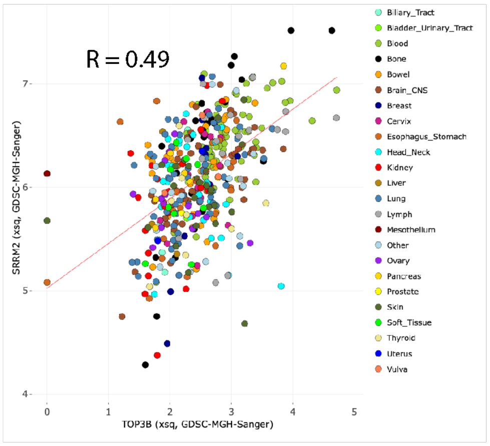


#### NCI-60

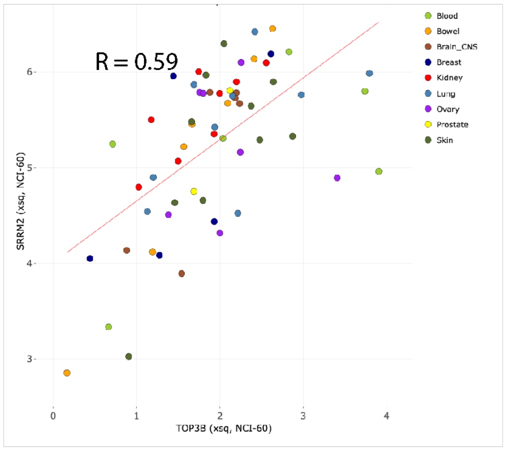


#### Sarcoma CellMiner (NCI)

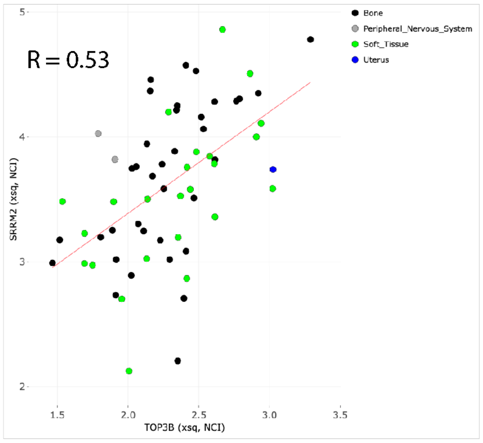


#### SCLC TumorMiner (NCI)

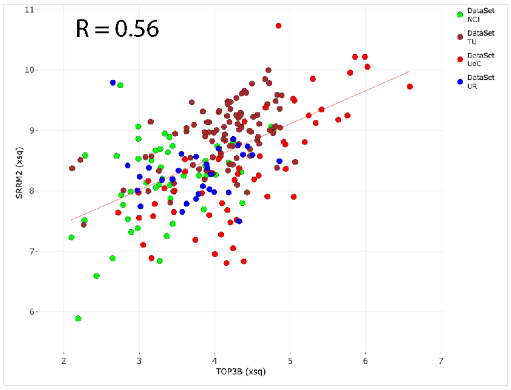

**Figure S6: *TOP3B* mRNA expression profiles are correlated with multiple components of the spliceosome:** Correlations of mRNA expression profiles [in xsq, representing $\log_2(\text{FPKM}+1)$] of *TOP3B* with indicated components of the spliceosome complex from RNA-sequencing datasets in different data bases, including CCLE, GDSC, NCI-60, Sarcoma CellMiner, ACC CellMiner, and SCLC TumorMiner (https://discover.nci.nih.gov/). **(A).** SF1 (E complex) **(B).** SNRNP70 (U1 snRNP complex) **(C).** SF3A1 (U2 snRNP complex) **(D).** SNRNP200 (U5 snRNP complex) **(E).** DHX15 (ILS complex) **(F).** SRRM2 ($B^{act}$, C, P and ILS complex).

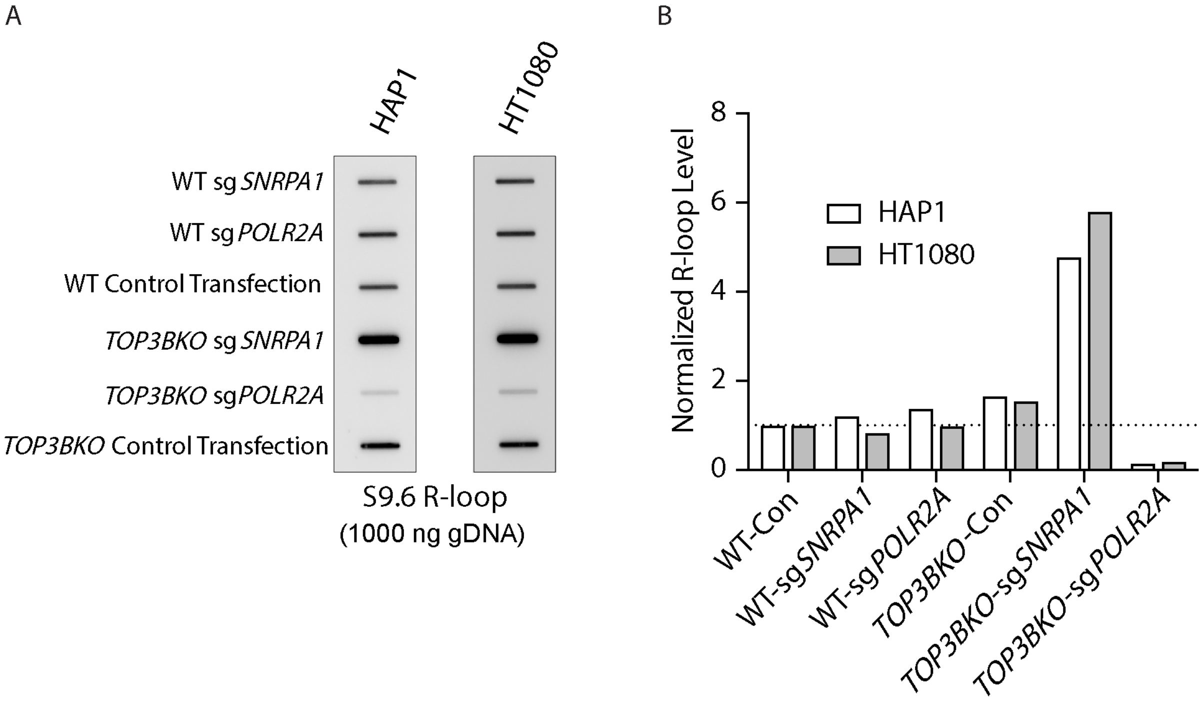



**Figure S7. Depletion of SNRPA1 under *TOP3BKO* background led to significant increase in the level of R-loops: (A).** Genomic DNA was extracted using a DRIP protocol after the WT and *TOP3BKO* cells were transduced with sg*SNRPA1* or sg*POLR2A* for 72 hours. 1000 ng of genomic DNA from each sample for both HAP1 and HT1080 cells was blotted on the dot-blot and immunoprobed with S9.6 antibodies, representing the level of R-loops. **(B).** Quantification of R-loop levels was done with Image Lab software and normalized to the Control Transfection sample for WT cells.

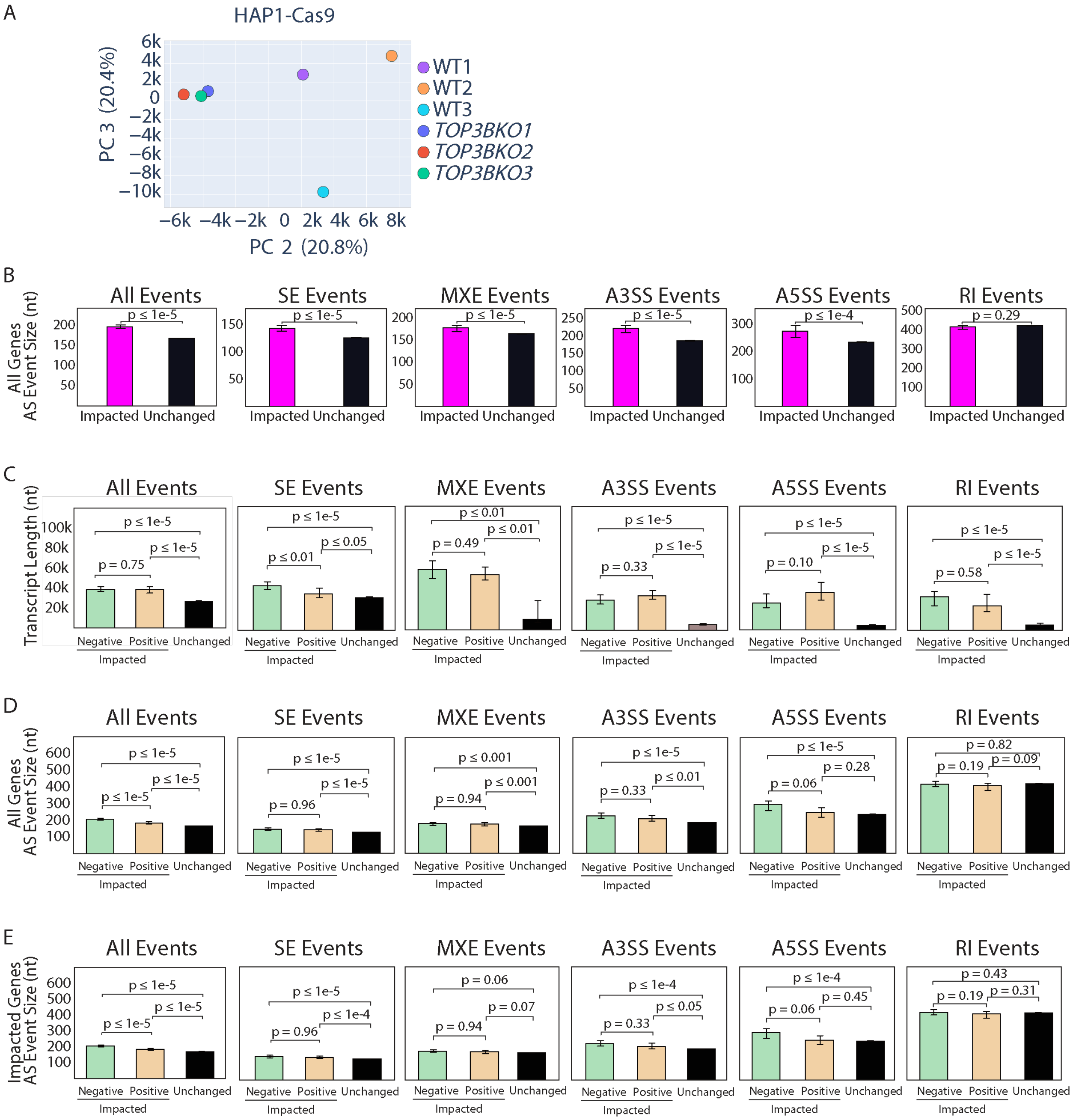


**Figure S8. Analysis of the impact of TOP3B on alternative splicing patterns in HAP1-Cas9 cells: (A).** Principal Component Analysis of the RNA-Seq samples for HAP1-Cas9-WT and *TOP3BKO* cells in triplicates. **(B).** Bar graphs comparing the median lengths/sizes of the exons/introns between all “Impacted” and all “Unchanged” AS events across all genes, shown here for combined all events and each of the five AS categories. Error bars represent the 95% confidence interval, and Mann Whitney U was used to calculate the p values. **(C).** Bar graphs representing the median lengths of transcripts upon loss of TOP3B for combined all events and each of the five AS categories. Genes impacted by loss of TOP3B are in green and orange, representing negatively impacted and positively impacted genes, respectively. Genes that are unchanged upon the loss of TOP3B are represented by black bars. Error bars represent the 95% confidence interval, and Mann Whitney U was used to calculate the p values. **(D).** Same as in (C), except all bars represent the median lengths/sizes of the exons/introns between all AS events in all genes. **(E)**. Same as in (D), expect that only AS events in impacted genes are considered, and unchanged genes are excluded from the analysis. AS events in genes that do not exhibit any change upon loss of TOP3B are excluded from this analysis.

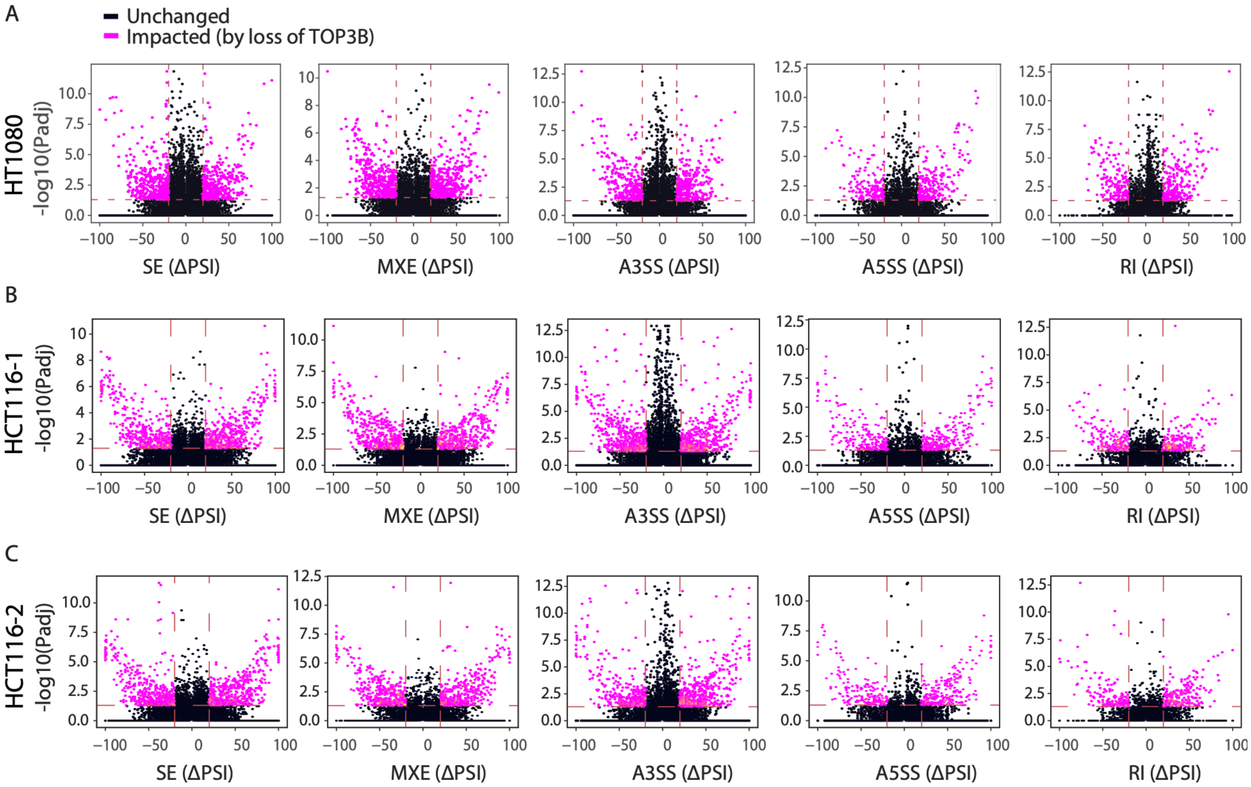


**Figure S9. Impact of loss of TOP3B on alternative splicing pattern in HT1080 and HCT116 cells:** Scatter plots representing the impact of loss of TOP3B on different alternative splicing events, in different AS categories. Events with changes in PSI $\geq$ 20% and an adjusted p-value $\leq$ 0.05 are shown in magenta and considered “HIT” events. NONHIT events are shown in black. All data are from isogenic pairs of WT and *TOP3BKO* cells. **(A).** HT1080 cells. **(B-C).** HCT116-*TOP3BKO*-Clone1 and Clone2.

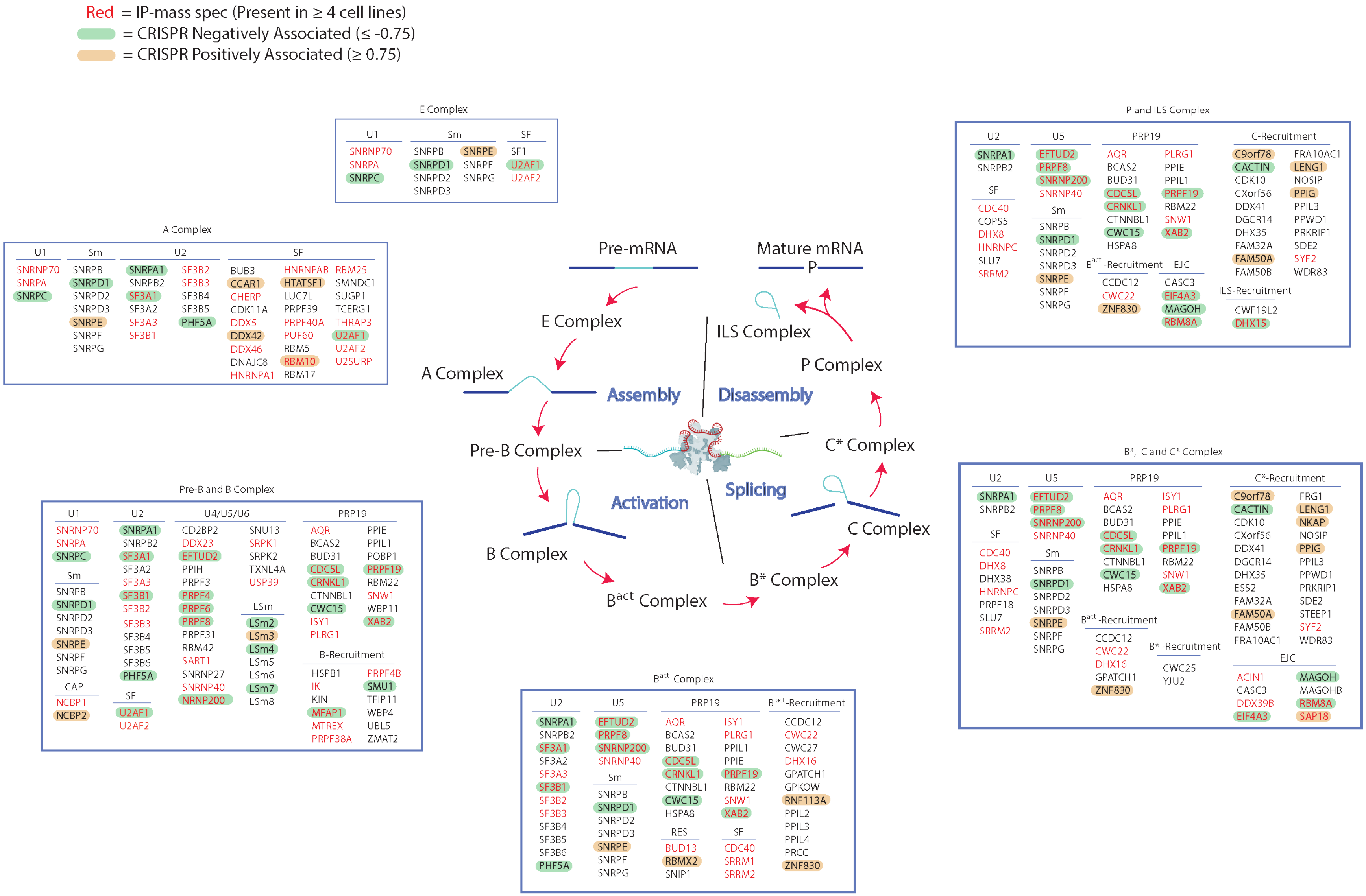

Red = IP-mass spec (Present in ≥ 4 cell lines)
= CRISPR Negatively Associated (≤ -0.75)
= CRISPR Positively Associated (≥ 0.75)

Pre-mRNA
E Complex
A Complex
Pre-B Complex
B Complex
$B^{act}$ Complex
B* Complex
C Complex
C* Complex
P Complex
ILS Complex
Mature mRNA
P
Assembly
Activation
Splicing
Disassembly

E Complex
U1
SNRNP70
SNRPA
SNRPC
Sm
SNRPB
SNRPD1
SNRPD2
SNRPD3
SNRPE
SNRPF
SNRPG
SF
SF1
U2AF1
U2AF2

A Complex
U1
SNRNP70
SNRPA
SNRPC
Sm
SNRPB
SNRPD1
SNRPD2
SNRPD3
SNRPE
SNRPF
SNRPG
U2
SNRPA1
SNRPB2
SF3A1
SF3A2
SF3A3
SF3B1
SF3B2
SF3B3
SF3B4
SF3B5
PHF5A
SF
BUB3
CCAR1
CHERP
CDK11A
DDX5
DDX42
DDX46
DNAJC8
HNRNPA1
HNRNPAB
HTATSF1
LUC7L
PRPF39
PRPF40A
PUF60
RBM5
RBM10
RBM17
RBM25
SMNDC1
SUGP1
TCERG1
THRAP3
U2AF1
U2AF2
U2SURP

Pre-B and B Complex
U1
SNRNP70
SNRPA
SNRPC
Sm
SNRPB
SNRPD1
SNRPD2
SNRPD3
SNRPE
SNRPF
SNRPG
CAP
NCBP1
NCBP2
U2
SNRPA1
SNRPB2
SF3A1
SF3A2
SF3A3
SF3B1
SF3B2
SF3B3
SF3B4
SF3B5
SF3B6
PHF5A
SF
U2AF1
U2AF2
U4/U5/U6
CD2BP2
DDX23
EFTUD2
PPIH
PRPF3
PRPF4
PRPF6
PRPF8
PRPF31
RBM42
SART1
SNRNP27
SNRNP40
NRNP200
SNU13
SRPK1
SRPK2
TXNL4A
USP39
LSm
LSm2
LSm3
LSm4
LSm5
LSm6
LSm7
LSm8
PRP19
AQR
BCAS2
BUD31
CDC5L
CRNKL1
CTNNBL1
CWC15
ISY1
PLRG1
PPIE
PPIL1
PQBP1
PRPF19
RBM22
SNW1
WBP11
XAB2
B-Recruitment
HSPB1
IK
KIN
MFAP1
MTREX
PRPF38A
PRPF4B
SMU1
TFIP11
WBP4
UBL5
ZMAT2

$B^{act}$ Complex
U2
SNRPA1
SNRPB2
SF3A1
SF3A2
SF3A3
SF3B1
SF3B2
SF3B3
SF3B4
SF3B5
SF3B6
PHF5A
U5
EFTUD2
PRPF8
SNRNP200
SNRNP40
Sm
SNRPB
SNRPD1
SNRPD2
SNRPD3
SNRPE
SNRPF
SNRPG
PRP19
AQR
BCAS2
BUD31
CDC5L
CRNKL1
CTNNBL1
CWC15
HSPA8
ISY1
PLRG1
PPIL1
PPIE
PRPF19
RBM22
SNW1
XAB2
RES
BUD13
RBMX2
SNIP1
SF
CDC40
SRRM1
SRRM2
$B^{act}$-Recruitment
CCDC12
CWC22
CWC27
DHX16
GPATCH1
GPKOW
RNF113A
PPIL2
PPIL3
PPIL4
PRCC
ZNF830

B*, C and C* Complex
U2
SNRPA1
SNRPB2
SF
CDC40
DHX8
DHX38
HNRNPC
PRPF18
SLU7
SRRM2
U5
EFTUD2
PRPF8
SNRNP200
SNRNP40
Sm
SNRPB
SNRPD1
SNRPD2
SNRPD3
SNRPE
SNRPF
SNRPG
PRP19
AQR
BCAS2
BUD31
CDC5L
CRNKL1
CTNNBL1
CWC15
HSPA8
ISY1
PLRG1
PPIE
PPIL1
PRPF19
RBM22
SNW1
XAB2
$B^{act}$-Recruitment
CCDC12
CWC22
DHX16
GPATCH1
ZNF830
B*-Recruitment
CWC25
YJU2
C*-Recruitment
C9orf78
CACTIN
CDK10
CXorf56
DDX41
DGCR14
DHX35
ESS2
FAM32A
FAM50A
FAM50B
FRA10AC1
FRG1
LENG1
NKAP
NOSIP
PPIG
PPIL3
PPWD1
PRKRIP1
SDE2
STEEP1
SYF2
WDR83
EJC
ACIN1
CASC3
DDX39B
EIF4A3
MAGOH
MAGOHB
RBM8A
SAP18

P and ILS Complex
U2
SNRPA1
SNRPB2
SF
CDC40
COPS5
DHX8
HNRNPC
SLU7
SRRM2
U5
EFTUD2
PRPF8
SNRNP200
SNRNP40
Sm
SNRPB
SNRPD1
SNRPD2
SNRPD3
SNRPE
SNRPF
SNRPG
PRP19
AQR
BCAS2
BUD31
CDC5L
CRNKL1
CTNNBL1
CWC15
HSPA8
PLRG1
PPIE
PPIL1
PRPF19
RBM22
SNW1
XAB2
$B^{act}$-Recruitment
CCDC12
CWC22
ZNF830
EJC
CASC3
EIF4A3
MAGOH
RBM8A
C-Recruitment
C9orf78
CACTIN
CDK10
CXorf56
DDX41
DGCR14
DHX35
FAM32A
FAM50A
FAM50B
FRA10AC1
LENG1
NOSIP
PPIG
PPIL3
PPWD1
PRKRIP1
SDE2
SYF2
WDR83
ILS-Recruitment
CWF19L2
DHX15

**Figure S10 Functional and physical associations of TOP3B with various components of the spliceosome complex:** The spliceosome is a large and dynamic complex that undergoes several re-configurations consisting of different subunits at different stages of the pre-mRNA splicing, summarized and illustrated in the central counterclockwise circle. The protein components of different sub-complexes are categorized and listed in the blue boxes. A protein that physically interacts with TOP3B in at least four out of five examined cell lines is in red. Proteins highlighted in green negatively associate with TOP3B in the loss-of-function CRISPR screen, and genes highlighted in orange positively associate with TOP3B in the same screen.
